# Multimodal characterization of sensorimotor peripheral neuropathy in a preclinical mouse model of SCA3

**DOI:** 10.64898/2026.11.30.770304

**Authors:** Juan P. Mato, Jacen Emerson, John Hayes, Arsal Naeem, Maeha Sridharan, Grant G. Griesman, Vivian I. Schmidt, Hayley S. McLoughlin

## Abstract

Spinocerebellar ataxia type 3 (SCA3), also known as Machado Joseph disease, is the most common dominantly inherited ataxia caused by a toxic gain-of-function CAG expansion in *ATXN3*. Currently, no effective preventive or disease-modifying treatments exist for this uniformly fatal disorder. This progressive, multisystem disorder is typified by neuronal degeneration and demyelination of critical parts of the central nervous system. Additionally, more than half of individuals with SCA3 also exhibit peripheral neuropathy symptoms like reduced limb sensation or burning pains, significantly impacting quality of life and contributing to mobility impairments. However, exploration into cell types and disease mechanisms underlying SCA3 peripheral nervous system abnormalities remains limited by lack of comprehensive SCA3 animal model characterizations. This study employs the transgenic full-length human mutant ATXN3 YACQ84 (Q84/Q84) mouse to assess progression of sensorimotor behaviors, nerve conduction abnormalities, and ultrastructural features of neuropathy. Longitudinal nerve conduction studies in Q84/Q84 mice show prominent sensorimotor nerve conduction velocity reductions and loss of sural nerve signal amplitudes. Behaviorally, Q84/Q84 mice display hypersensitivity to thermal stimuli and hyposensitivity to mechanical stimuli, with impairments in balance and coordination. Histological analysis of Q84/Q84 peripheral nerves reveals combined neuronal and glial pathology, characterized by loss of both large myelinated and small unmyelinated fibers, alongside demyelination pathologies. Transcriptomic analyses of Q84/Q84 sciatic nerves and dorsal root ganglia revealed widespread differential gene expression spanning diverse somatosensory pathways, with dorsal root ganglia tissue also displaying substantial alternative splicing dysregulation. Our results characterize significant peripheral neuropathy in a robust SCA3 mouse model, providing a strong foundation for future mechanistic and preclinical therapeutic studies of peripheral neuropathy in SCA3.

## Introduction

Spinocerebellar ataxia type 3 (SCA3), or Machado-Joseph disease, is the most prevalent dominantly inherited ataxia, accounting for 20-50% of families affected by ataxia worldwide [7]. This multisystemic neurodegenerative disease is caused by a polyglutamine (polyQ) expansion in the ubiquitously expressed ATXN3 gene, resulting in protein misfolding and nuclear accumulation of the mutant ATXN3 protein in vulnerable cell types [50,52]. This pathology is associated with progressive atrophy of the cerebellum, brainstem, and spinal cord, and functionally presents as cerebellar ataxia and eventual respiratory failure [50,52,63]. Despite its prevalence and universal lethality, no preventative treatments are available for SCA3 patients, stressing the importance of accelerating preclinical research toward mechanistic and therapeutic discoveries.

Natural history studies in patients with SCA3 have identified peripheral neuropathy, defined as persistent damage to the peripheral nervous system, as a prevalent and clinically significant feature of disease [14,15,22,25,37,44,45,58,75,78,80]. More than half of patients develop progressive peripheral nerve conduction deficits, predominantly marked by reduced sensory nerve action potentials (SNAPs) and compound muscle action potentials (CMAPs), alongside variable sensorimotor symptoms including pain, reflex abnormalities, numbness, abnormal gait, and weakness [14,15,22,25,37,44,45,58,59,75,78,80]. These functional deficits have been documented alongside volumetric loss of peripheral nerves and have been detected even prior to the onset of ataxia in the relatively few studies that have examined preataxic stages [37,41]. Key peripheral nerve cell types, including lower motor neurons, dorsal root ganglia (DRG) sensory neurons, and Schwann cells exhibit pathological mutant ATXN3 accumulation in postmortem SCA3 tissue, a pathology linked to toxic disease mechanisms such as protein aggregation, disrupted proteostasis, and transcriptional dysregulation [36,50,52,75]. In line with this, patients exhibit loss of DRG sensory neurons and their peripheral fibers, along with demyelination of surviving fibers, underscoring their contribution to SCA3 peripheral neuropathy [34,36,75].

There remain significant gaps in understanding the mechanisms underlying peripheral neuropathy in SCA3, including the contribution of sensory neuropathy to ataxia, the specific cell types driving peripheral pathology, and the mechanisms by which polyQ expansion induces neural dysfunction. To address these gaps, mouse models offer crucial experimental platforms with precise genetic control, access to relevant tissues, and large sample sizes under standardized conditions and accelerated timelines. While SCA3 mouse models have been instrumental in elucidating central nervous system (CNS) pathology, particularly in regions susceptible to neuronal loss and demyelination, peripheral neuropathy remains comparatively under characterized, posing a barrier to translational advancement [10,12,51,60]. To address this, we recently performed a comprehensive functional, structural, and transcriptional characterization of peripheral neuropathy in the SCA3 Knock-In Q300 (KI) mouse model [49]. However, the KI mouse’s translatability to human patients is restricted by its expression of the endogenous mouse *Atxn3* with a hyperexpanded CAG tract. In contrast, the transgenic YACQ84 mouse overexpressing full-length human mutant *ATXN3* [10] exhibits multiple SCA3-related CNS pathologies and progressive motor deficits that are responsive to anti-*ATXN3* antisense oligonucleotide (ASO) therapy [51,60,64–67]. However, to date, the YACQ84 model’s utility for peripheral studies is limited because its neuropathy has only been characterized once, in the model’s original description, which provided only qualitative reports of late-stage peripheral nerve damage [10].

Here, we thoroughly characterized patient-relevant electrophysiological, behavioral, structural, and transcriptional features of peripheral neuropathy in the YACQ84 mouse model. YACQ84 sural and sciatic nerves demonstrated severe sensorimotor nerve conduction deficits alongside sensory and motor behavioral impairments that mimic the human disease. These functional deficits were associated with structural damage and pathology in neural tissues involved in sensorimotor information processing, including the spinal cord, DRG, and both myelinated and unmyelinated peripheral nerve fibers. Transcriptomic analyses in late-stage YACQ84 DRG and sciatic nerves showed widespread dysregulated transcript expression related to peripheral neuropathy, highlighting these tissues as important sites for peripheral SCA3 pathophysiology. Altogether, our findings establish the YACQ84 mouse as a reliable model of SCA3 peripheral disease driven by overexpression of human mutant ATXN3 biology, providing a platform for future mechanistic and therapeutic studies with improved translatability to human patients.

## Materials and Methods

### Mice

Animal procedures were conducted in accordance with the United States Public Health Service’s Policy on Humane Care and Use of Laboratory Animals and approved by the University of Michigan Institutional Animal Care and Use of Laboratory Animals. All mice were housed in a room following standard 12-hour light/dark cycles with food and water available ad libitum. Mice of both sexes were enrolled across all experiments and the number of mice of each sex are described for each experiment **(Suppl. Table 1)**. All mice were genotyped using tail segments collected pre-weaning and confirmed postmortem, as previously described [51]. The YACQ84 mouse model expresses four copies of the human mutant *ATXN3* gene at homozygosity (Q84/Q84) with an average CAG repeat length of 75 ± 1.3 and the wildtype (WT/WT) mice from this strain express two copies of endogenous *Atxn3* with 6 CAG repeats. YACQ84 mice were genotyped via qPCR of the human *ATXN3* transgene using Taqman primer probes (forward 5′-FAM-ACAGCAGCAAAAGCAGCAA-3′, reverse 5′-CCAAGTGCTCCTGAACTGGT-3′, probe CTGCCATTCTCATCCTC). CAG repeat length was calculated by fragmentation analysis (peak amplicon fragment size – 66)/3) of isolated tail DNA (Laragen, San Diego, CA), and homozygous Q84/Q84 mice with average repeat lengths below 73 CAGs were excluded from the study, as previously reported [65].

### Nerve Conduction Studies

Mice were anesthetized with isoflurane (VetOne) and placed under a heating lamp to maintain body temperature at approximately 34°C. Recordings were collected using the UltraPro S100 EMG/NCS (Natus Medical). Sural nerve SNCVs and SNAPs were measured by applying antidromic supramaximal stimulation at the ankle with stainless steel needle electrodes (Natus Medical) and recording from the dorsum of the foot. SNCVs were determined by dividing the length (mm) between the recording and stimulating electrodes by the sensory nerve action potential take-off latency (m/s) to reach the recording electrode. MNCVs and CMAPs were recorded from the sciatic nerve by applying orthodromic supramaximal stimulation to both the sciatic notch and ankle and recording from the dorsum of the foot. The distance between the sciatic notch and ankle electrodes (mm) was divided by the difference in the take-off latencies (m/s) to calculate MNCV. .

### Behavioral Assessments

All behavior assessments were performed longitudinally at 8, 16, and 24 weeks-of-age in WT/WT and Q84/Q84 mice. Behavior studies and nerve conduction tests were conducted in separate cohorts of mice. Data were compared to sex- and age-matched WT/WT littermate controls. Weights were recorded at each timepoint prior to behavior testing. Open Field tests were conducted in a photobeam open field apparatus (San Diego Instruments, San Diego, CA) to measure free-roam locomotor and exploratory activity. Locomotion was evaluated by measuring the number of x/y-axis beam breaks during a 30-minute trial. Balance beam testing was performed to assess balance and coordination, as previously described [51]. Briefly, mice underwent two consecutive days of training in which they are familiarized with crossing a 5 mm round balance beam. A dark box shelter filled with chow was positioned at the end of the beam to incentivize movement. Following the two-day training period, latency to cross the beam was recorded in two trials and averaged per mouse. Falls from the beam were scored as 30 seconds. Von Frey tests examined non-noxious mechanical sensitivity as previously described [54]. Mice were placed in wire-mesh bottom plexiglass cages (Ugo Basile, VA, Italy) for 45-minute habituation periods with at least one littermate. Mice underwent habituation procedures for three consecutive days before Von Frey testing on the third day. A calibrated logarithmic series of monofilaments (Ugo Basile, VA, Italy), each with a set force (g) applied upon buckling, was applied to the plantar surface of the mouse hindpaw until buckling. A rapid withdrawal or grooming of the hindpaw was marked as a positive response. Two replicates of a 5-trial series were conducted on each mouse, and the 50% g threshold was determined for each replicate. An average of two replicates was calculated for each timepoint. Thermal hindpaw withdrawal latency tests assessed nociceptive hindlimb sensitivity to heat stimuli. Immediately after Von Frey habituation, mice habituated for 45 minutes in a plexiglass-bottom thermal testing apparatus as previously described [18] (Ugo Basile, VA, Italy). Following the third day of habituation, a light source was positioned immediately beneath the plantar surface of the hindpaw. The light source was set to 60% infrared intensity, delivering consistent heat with a beam cutoff time of 20 seconds to prevent tissue damage. Time between heat activation and paw withdrawal responses was recorded in seconds with an analgesia meter (Ugo Basile, VA, Italy). 5-6 responses from alternating paws were averaged per mouse. Withdrawal responses were excluded from analyses if mice had stepped in urine or appeared agitated during testing.

### Immunohistochemistry and Immunofluorescence

1X phosphate buffered saline (PBS) perfused sciatic nerves, DRG, and spinal cords collected from 24-week Q84/Q84 and age-matched WT/WT littermates were postfixed in 4% paraformaldehyde overnight and then cryopreserved in 30% sucrose. Cryostat-sectioned tissues were washed in PBS and underwent antigen retrieval for 30 minutes in sodium citrate buffer at 80°C before undergoing immunohistochemical or immunofluorescent staining.

For immunohistochemistry, endogenous peroxidase activity was quenched via 1% H2O2 incubation for 30 minutes. Sections were then blocked for 1 hour in tris-buffered saline, Triton-X and 5% goat serum before incubation in mouse anti-ATXN3 (1H9) primary antibody (1:500, MAB5360, Millipore, Billerica, MA) overnight at 4°C. Next, tissues were rinsed and incubated in biotin anti-mouse secondary antibody (1:1000, 30044, Vector Labs) before undergoing a 1-hour ABC solution incubation (PK-4000, Vector Labs) and DAB reaction (SK-4100, Vector Labs). Slides were dehydrated and cleared in ethanol and xylene washes and coverslipped with DPX mounting medium (13510, Electron Microscopy Sciences). Single plane images of sections were taken on a Nikon Ti2 Widefield microscope.

For immunofluorescent visualization of ATXN3, spinal cord and sciatic nerve sections were first blocked for 1 hour at room temperature (M.O.M kit, FMK-2201, Vector). Spinal cord sections were treated with antibodies for NeuN (1:200, ABN78A4, Abcam) and ATXN3 (1H9, 1:500, MAB5360, Millipore) whereas sciatic nerve sections were treated with identical ATXN3 antibody in addition to S100β (Schwann cells, 1:200, ab52642, Abcam). Sciatic nerve macrophage immunofluorescent visualization was completed by blocking sections in Triton X-100 and 5% BSA prior to incubation in Iba1 antibody (macrophages, 1:200, PA5-21274, ThermoFisher) and MBP (myelin, 1:1000, ab7349, Abcam). Primary antibody incubation was done overnight at 4°C. Sections were then incubated in the corresponding Alexafluor secondary antibody (1:1000, Invitrogen, A11008, A21247, A11004) for 1 hour and nuclei were stained with DAPI (1:100, D9542, Sigma Aldrich) for 15 minutes at room temperature before mounting with Prolong Gold Antifade Reagent (P36930, ThermoFisher). Max Z projections were captured on a Leica Stellaris-5 Confocal microscope and immunofluorescent signal intensity was quantified in Cell Profiler [32]. All white and gray matter were included in the quantified regions for spinal cord pathology assessments and represents two averaged sections per mouse.

### Peripheral nerve structural assessments

Mice were transcardially perfused first with 1X PBS, then with 2.5% glutaraldehyde and 4% PFA in 1X PBS. Sural and sciatic nerves were dissected and postfixed in 2% paraformaldehyde, 2.5% glutaraldehyde in 0.1M sodium cacodylate buffer (15960-01, Electron Microscopy Sciences) for two weeks at 4°C. Processing of TEM tissue was done by the University of Michigan’s Microscopy Core according to their protocol. Briefly, postfixed tissue was en bloc stained in 2% aqueous uranyl acetate, washed and dehydrated, then infiltrated with a graded resin series before polymerizing. Polymerized resin blocks were ultra-thin sectioned at 70 nm using a DiATOME Ultra 45 diamond knife (DiATOME) and a Leica EM UC7 ultramicrotome (Leica Microsystems). Nerve tissue with compromised connective tissue integrity was excluded from analysis to minimize confounding tissue artifact. Myelinated axon densities were measured by counting individual fibers in three averaged nerve cross sections per mouse imaged at 40x (ThermoFisher EVOS). Counting was done in ImageJ, and density was calculated by dividing axon counts by the measured area (µm^2^). To assess axon diameters and g-ratios, nerve ultrathin sections were imaged on a JEOL JEM-1400 microscope. Diameters and g-ratios of 300 randomly selected axons were measured per mouse using MyelTracer software [33]. MyelTracer was used to quantify abnormal axons among surviving axons in 8-week sural and 16-week sciatic nerves. The percentage of axons classified as “abnormal” was calculated per quantified image and these axons were excluded from g-ratio and axon diameter measurements. Axons were labeled as abnormal based on the following pathologies: severely decompacted, collapsing, tomaculae, redundantly myelinated, onion blooms, and/or thinly myelinated [17,62,74,75,77].

Intraepidermal fiber densities were completed by first perfusing mice with 1X PBS. Plantar footpads were dissected and postfixed for 1 hour in Zamboni fixative (NC9335034, Newcomer Supply), and then cryopreserved in 30% sucrose overnight. Footpads were cryoembedded and sectioned at 30 µm. Sections were permeabilized and blocked in Triton X100 and 5% BSA and incubated in anti-mouse PGP9.5/UCHL1 primary antibody (1:2000, 50-553-564, Proteintech) overnight at 4°C. Sections were then incubated in the corresponding Alexafluor secondary antibody (1:2000, Invitrogen, A11008) for 1 hour and nuclei were stained with DAPI (1:100, D9542, Sigma Aldrich) before mounting with Prolong Gold Antifade Reagent (P36930, ThermoFisher). Max Z projections were captured on a Nikon AXR NSPARC confocal microscope. PGP9.5+ intraepidermal fibers were counted according to the European Federation of Neurological Societies/Peripheral Nerve Society’s guidelines and divided by epidermal length (mm) to calculate intraepidermal fiber density (IEFD). IEFDs were averaged across sections for each mouse, as previously described [19,40]. All mice included in IEFD studies were naïve to rotarod testing, which we found could damage epidermal fibers.

### RNA extraction and bulk RNA sequencing

DRG and sciatic nerves were dissected from 24-week WT/WT and Q84/Q84 mice and immediately flash-frozen. DRG and sciatic nerves were kept in liquid nitrogen and pulverized with a cooled pestle before undergoing homogenization with a motorized pestle in TRIzol (Invitrogen, 15596018) or Buffer RLT, respectively (Qiagen, 79216). RNA extraction was performed using the RNeasy Plus Mini Kit (Qiagen, 74134) for DRG while the RNeasy Fibrous Tissue Mini Kit (Qiagen, 74704) was used for sciatic nerves, per the manufacturer’s protocol. RNA samples were submitted to the University of Michigan Advanced Genomics Core for library preparation and Illumina Next Generation Sequencing on a NovaSeq Flowcell. Libraries were prepared using NEBNext Poly(A) mRNA Magnetic Isolation Module (NEB, E7490) and NEBNext UltraExpress RNA Library Prep Kit (NEB, E3330). FASTQ files provided by the University of Michigan Advanced Genomics Core underwent quality control using FastQC (version 0.12.1) to ensure all samples used had sufficient read depth (>75 million paired-end reads) and check the adapter content. All FASTQ files had <20% adapter content, so no trimming was performed. FASTQ files were aligned to the GRCm39 mouse reference genome using STAR (version 2.7.10b,). Differential gene expression was performed in RStudio (2025.05.0+513,; R version 4.4.2) using DESeq2 (version 1.46.0). Differential gene expression principal component analysis (PCA) was performed on unfiltered, variance stabilized data in the DESEQ2 package. DRG and sciatic nerve genes were considered differentially expressed if they passed a significance threshold of Padj < 0.05 and log2FC > |1.0|. Fragments Per Kilobase of transcript per Million mapped read (FPKMs) were normalized to WT/WT by dividing WT/WT and Q84/Q84 FPKMs by the average of all WT/WT FPKM values for each transcript. FPKMs were used to evaluate differences in sensory neuron subtype markers over DESeq2-normalized analyses to better account for sample variability. WGCNA was performed in RStudio using the WGCNA package (version 1.73) and the following parameters: soft thresholding power was set at 10 for the DRG data and 20 for the sciatic nerve data, minimum module size of 30 for both data sets.

Pearson’s correlation tests were used to determine module-trait associations. All gene ontology (GO) analyses were performed in the g:GOSt portion of g: Profiler (Kolberg et al., 2023) using the default settings. rMATS (version 4.1.2) was used in paired end mode with the variable read length setting turned on for alternative splicing analysis. Raw rMATs outputs were then analyzed using Maser (version 1.24.0) where splicing events with less than 5 reads were discarded. PCA for alternative splicing was performed in Maser after removing low coverage events. Splicing events were considered significant if they passed a significance threshold of FDR < 0.05 and ΔPSI > |0.1|. All ΔPSI values are converted from a ratio to a percentage with a threshold-adjusted ΔPSI > |10%| accordingly. Cell type expression data for enrichment analyses were extracted from published DRG (GSE154659) and sciatic nerve (GSE198582) single nucleus RNAseq atlases. All cell types in each atlas were used, and no cell type labels were changed for these analyses. For the DRG atlas only C57 naïve cells were used for this analysis. Raw counts files for each atlas downloaded from the GEO repository were processed and normalized, based on read depth and cell counts, to generate average expression per cell type per gene. These values were used to calculate the proportion of each genes expression in each cell type (cell type A average gene 1 expression/Sum gene 1 expression across all cell types). The resulting proportion values are reported in the text for each gene that was identified as differentially expressed or spliced in prior analyses. Genes identified in prior analyses and not present in the atlas were not included in this analysis.

### Statistics

Statistical tests were conducted in GraphPad Prism 10.4.1 (GraphPad Software, La Jolla, CA). Shapiro-Wilk tests were used to confirm that all data followed a normal distribution before analysis with parametric tests. Comparisons between mice of different genotypes across multiple timepoints were evaluated using mixed-effects ANOVA, followed by Bonferroni multiple comparisons tests for post hoc analysis. Unpaired two-tailed Student’s t-tests were used in comparisons between mice of different genotypes at single timepoints. Specific statistical methods utilized for data quantification, as well as sample sizes by genotype and timepoint (n), are included in all figure legends. Mice of both sexes were combined for statistical analysis in all assessments except for mouse weight. No genotype-by-sex differences were discovered in nerve conduction and behavior studies, but histopathology and transcriptomic studies were not sufficiently powered to examine genotype-by-sex interaction. All data are presented as mean ± SD, and the notation of statistical significance is described in all figure legends.

## Results

### Q84/Q84 mice recapitulate electrophysiological and behavioral impairments consistent with SCA3 peripheral neuropathy

Clinical studies have marked peripheral sensorimotor nerve conduction deterioration as a progressive and prevalent feature of SCA3 pathophysiology. SNAPs and CMAPs are known to severely deteriorate throughout the disease timeline, reflecting loss of peripheral sensory and motor fibers, respectively [35]. Conduction velocities are also reduced in patients, albeit more mildly, reflecting modest secondary demyelination of these fibers [14,15,22,25,37,44,45,58,59,75,78,80]. To characterize progression of nerve conduction abnormalities in the YACQ84 (Q84/Q84) mouse, we conducted longitudinal nerve conduction studies in Q84/Q84 and WT/WT mice at 8, 16, and 24 weeks. We selected the 8-week timepoint based on prior evidence that suppression of ATXN3 expression initiated at this stage rescues motor deficits [51], highlighting its relevance as a therapeutic intervention window, whereas the 16- and 24-week timepoints were included to enable longitudinal assessment of peripheral neuropathy progression into potentially more advanced stages of neural dysfunction. SNAPs and sensory nerve conduction velocities (SNCVs) were recorded from the sural nerve by applying antidromic supramaximal stimulation **(Fig. 1a)**. Q84/Q84 mice demonstrated severe SNAP reductions **(Fig. 1b)**, indicating sural nerve sensory axon loss. SNCVs in Q84/Q84 mice were reduced **(Fig. 1c)**, albeit to a lesser extent than reported in established mouse models of demyelinating neuropathies, including diabetic neuropathy and Charcot–Marie–Tooth disease type 1A (CMT1A) [9,18,47,70]. This comparatively modest deficit suggests that demyelination in our model is likely a secondary rather than primary pathological feature. Dampened sensory nerve electrophysiology is often associated with behavioral sensory abnormalities, such as dampened reflexes and distal limb numbness, which can contribute to overall ataxia and accelerate disease-related decline in SCA3 patients with peripheral neuropathy [5,24,25,30,31,44,59]. To model progression of these symptoms, we performed the Hargreaves thermal hindpaw withdrawal latency (THWL) task for thermal/nociceptive reflexes and the Von Frey tactile test for mechanical sensation in Q84/Q84 and WT/WT mice at 8, 16, and 24 weeks [11,29]. On the THWL task, Q84/Q84 exhibited mildly but significantly quicker reflexive hindpaw withdrawals from a thermal stimulus **(Fig. 1d)**, suggesting a hyperalgesia phenotype wherein nociceptive and/or thermal response fibers may be dysfunctional. Notably, this phenotype is mild in Q84/Q84 mice relative to mouse models of other peripheral neuropathies [18,19,28]. Q84/Q84 showed significantly higher response thresholds on the Von Frey test at 24 weeks, reflecting patient loss of mechanical sensation and reflexes **(Fig. 1e)**.

**Fig 1.**
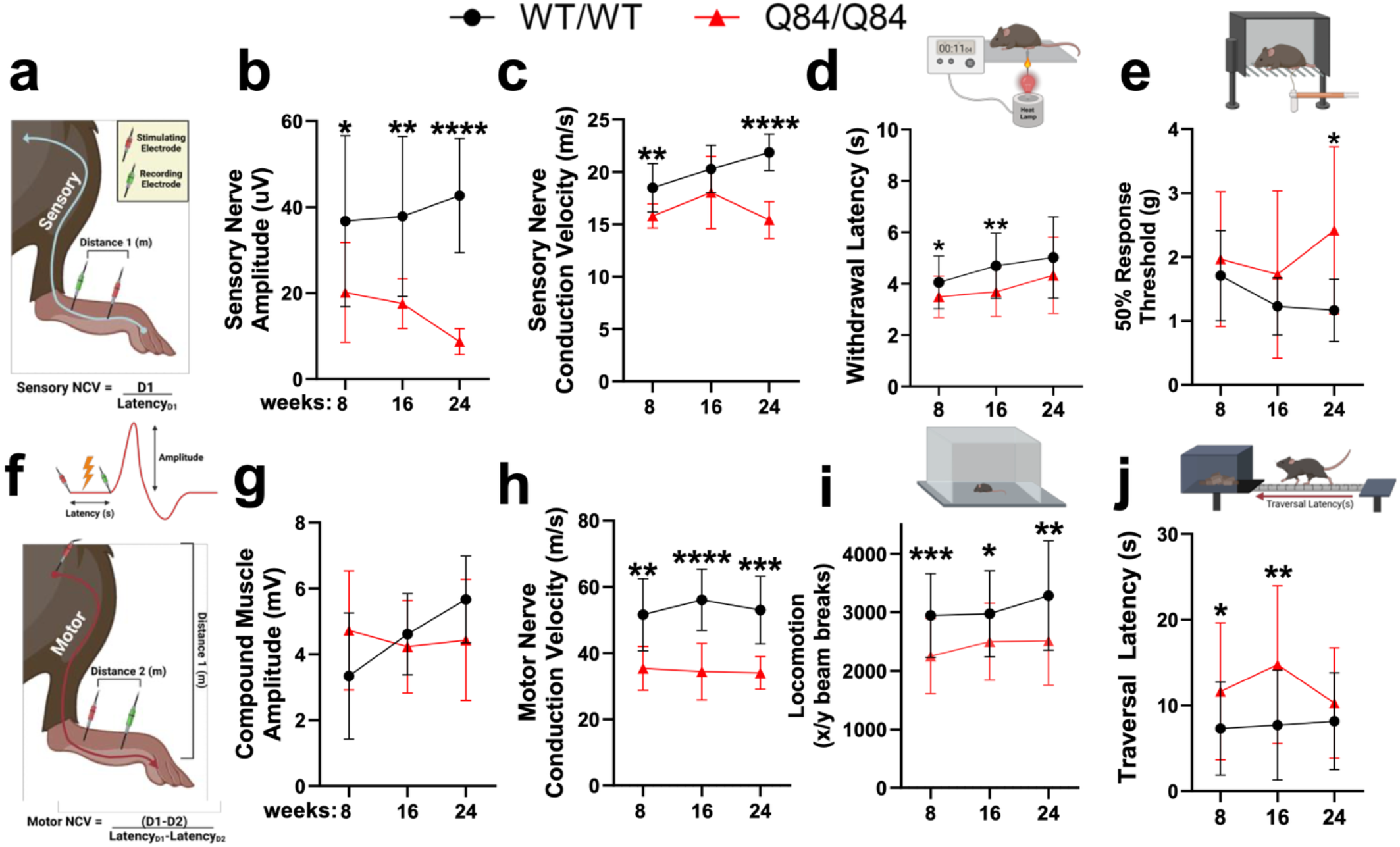
Q84/Q84 SCA3 mice display robust sensorimotor nerve conduction abnormalities and behavioral deficits. **a** Schematic of antidromic supramaximal stimulation for recording sensory nerve conduction amplitude and velocity in mouse sural nerves. **b** Sensory nerve amplitudes recorded from 8-, 16-, and 24-week WT/WT and Q84/Q84 sural nerves (n = 6-13/genotype/timepoint). **c** Sensory nerve conduction velocities recorded from 8-, 16-, and 24-week WT/WT and Q84/Q84 sural nerves (n = 6-13/genotype/timepoint). **d** Thermal hindpaw withdrawal latencies assessed in 8-, 16-, and 24-week WT/WT and Q84/Q84 mice (n = 15-27/genotype/timepoint). **e** Von Frey 50% response thresholds assessed in 8-, 16-, and 24-week WT/WT and Q84/Q84 mice (n = 7-17/genotype/timepoint). **f** Schematic of orthodromic supramaximal stimulation for recording compound muscle action potentials and motor nerve conduction velocities in mouse sciatic nerves. **g** Compound muscle amplitudes recorded from 8-, 16-, and 24-week WT/WT and Q84/Q84 sciatic nerves (n = 6-13/genotype/timepoint). **h** Motor nerve conduction velocities recorded from 8-, 16-, and 24-week WT/WT and Q84/Q84 sciatic nerves (n = 6-13/genotype/timepoint). **i** Open field total locomotion assessed in 8-, 16-, and 24-week WT/WT and Q84/Q84 mice (n = 21-26/genotype/timepoint). **j** Latency to traverse balance beam assessed in 8-, 16-, and 24-week WT/WT and Q84/Q84 mice (n = 17-24/genotype/timepoint). All data are represented as mean ± SD and were analyzed via mixed effects analysis with Bonferroni comparisons between genotypes (* p < 0.05, ** p < 0.01, *** p < 0.001, **** p < 0.0001) and timepoints.

Given the CMAP and motor nerve conduction velocity (MNCV) reductions reported in SCA3 patient nerve conduction studies, we assessed CMAPs and MNCVs from Q84/Q84 and WT/WT sciatic nerves at 8, 16, and 24 weeks through orthodromic supramaximal stimulation **(Fig. 1f)**. Q84/Q84 sciatic nerves exhibited no differences in CMAPs compared to WT/WT at any time point **(Fig. 1g)** but showed markedly reduced MNCVs **(Fig. 1h)**, suggesting possible demyelination of motor fibers without a corresponding loss of axonal integrity sufficient to reduce CMAPs. In hand with motor nerve conduction, we assessed overall mobility, balance, and coordination on the open field and balance beam tasks, respectively, at identical timepoints. Consistent with previous findings in our lab [51], Q84/Q84 mice showed reductions in overall locomotion over a 30-minute free-roam period in the open field **(Fig. 1i)**, phenocopying impaired patient mobility. This effect was not driven by anxiety, as Q84/Q84 and WT/WT mice showed identical percentages of time spent in the open field’s center **(Suppl. Fig. 1a)**. Additionally, Q84/Q84 mice showed early-stage reductions in rearing activity **(Suppl. Fig. 1a)**. Also consistent with previous findings, Q84/Q84 mice displayed greater traversal latencies on the balance beam relative to their WT/WT counterparts at 8 and 16 weeks, representing impaired balance and coordination that matches patient ataxia **(Fig. 1j)**. Of note, our recent work in a conditional KI SCA3 mouse in which mutant *Atxn3* is selectively silenced in DRG sensory neurons suggests this balance beam impairment may be largely driven by sensory neuropathy in SCA3 [49]. There were no differences between genotypes on the hindlimb clasping task at 24 weeks **(Suppl. Fig. 1b)**. Q84/Q84 mice replicated weight impairments, with males and females weighing less than WT/WT littermates, mirroring loss of body weight reported in SCA3 patients **(Suppl. Fig. 1c)** [42].

### Human mutant ATXN3 accumulation in DRG sensory neurons is associated with loss of sensory innervation in Q84/Q84 mice

Given the severe SNAP deficits and behavioral sensory abnormalities in Q84/Q84 mice, we sought to examine SCA3-related histopathology in DRG sensory neurons and their distal axonal projections. We first immunohistochemically evaluated DRG tissue for localization of ATXN3, the nuclear accumulation of which is a known hallmark of disease [50,52,67]. We performed this analysis at 24 weeks, a timepoint by which Q84/Q84 mice demonstrate severe SNAP reductions and mechanical desensitization. Q84/Q84 demonstrated ATXN3 accumulation consistently across all morphologically identified DRG sensory neurons in a nuclear pattern, highlighting the potential vulnerability of this cell population to the deleterious effects of mutant ATXN3 **(Fig. 2a)**. Importantly, this finding replicates the nuclear accumulation of ATXN3 in post-mortem SCA3 patient DRG [36,75]. To examine the integrity of these sensory neurons’ distal projections, we collected sural nerves from Q84/Q84 and WT/WT mice at 8 weeks, a timepoint at which Q84/Q84 sural nerves display severe SNAP reductions and processed them in cross section with en bloc staining using uranyl acetate to visualize individual myelinated fibers. Relative to WT/WT, Q84/Q84 sural nerves showed reduced myelinated fiber densities **(Fig. 2b, c, Suppl. Table 2)**. In line with this, transmission electron micrograph (TEM) imaging revealed signs of active myelinated fiber degeneration and a higher percentage of axons displaying abnormal pathology in Q84/Q84 sural nerves **(Suppl. Fig. 2)**. To explore further, we measured the diameters of surviving axons in this tissue and uncovered a preferential loss of large axons in Q84/Q84 mice **(Fig. 2d)**, signifying a biased insult to the large touch, vibration, and proprioceptive axons that may contribute to this model’s SNAP deficits and mechanosensory abnormalities. G-ratio measurements revealed only a modest demyelination in Q84/Q84 sural nerves **(Fig. 2e)**, matching the mild SNCV deficits seen in our nerve conduction studies and emphasizing axonal loss, not demyelination, as the prominent pathology in SCA3 sensory neuropathy. This pathology recapitulates the overt peripheral nerve fiber loss and structural damage reported in multiple clinical SCA3 studies [34,36,37,75].

**Fig 2.**
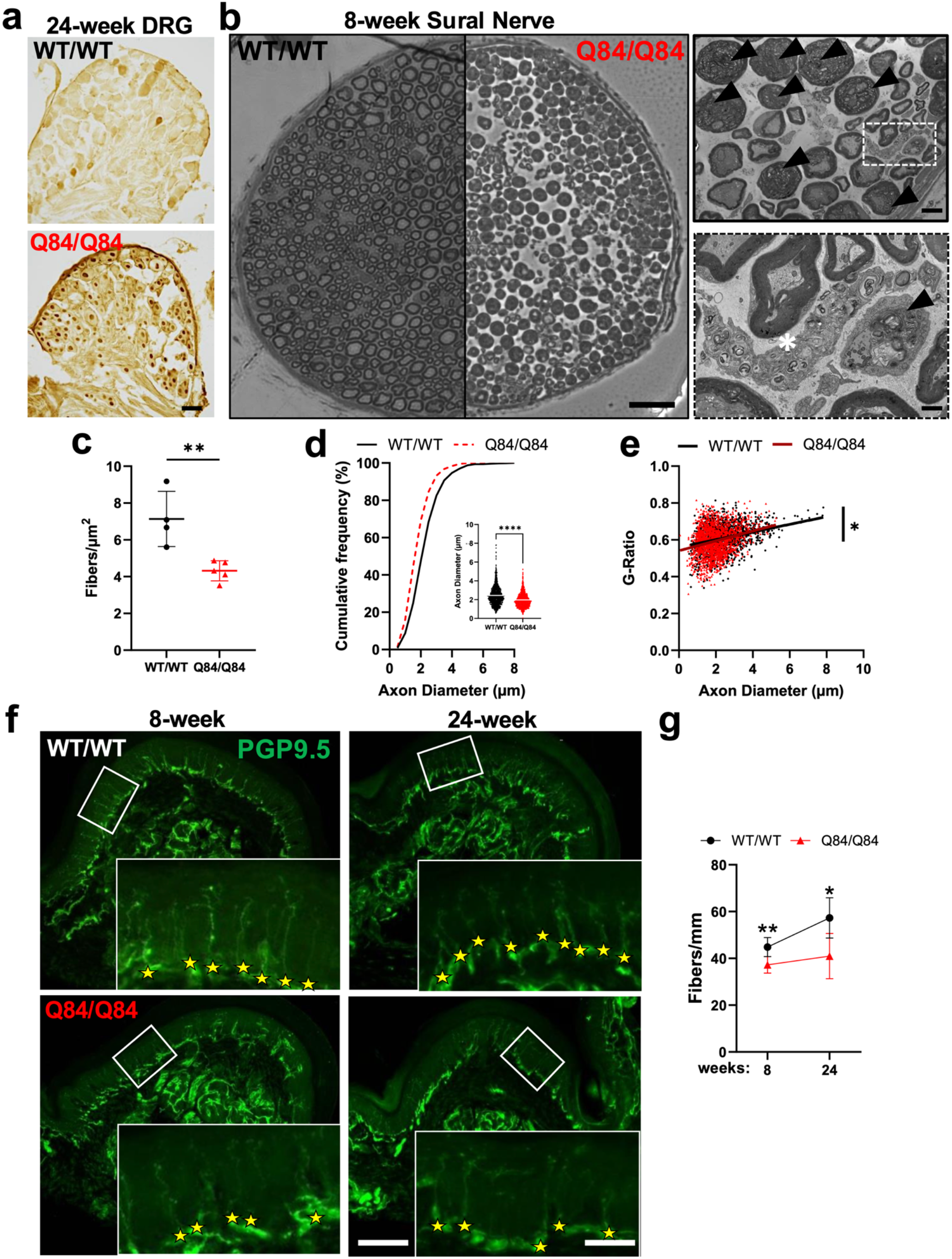
Human mutant ATXN3 accumulation in DRG sensory neurons is associated with loss of sensory innervation in Q84/Q84 mice. **a** Representative images of anti-ATXN3 immunohistochemistry from 24-week WT/WT and Q84/Q84 dorsal root ganglia (scalebar = 50 µm). **b** Representative images of 8-week WT/WT and Q84/Q84 sural nerve cross sections showing myelinated fiber density (scalebar = 30 µm). Higher magnification image of the same Q84/Q84 sural nerve cross section shows multiple degenerating axons (arrowheads, scalebar = 6 µm) and inset displays demyelinated axon (arrowhead) and macrophage cytoplasm containing engulfed myelin debris (asterisk, scalebar = 1 µm). **c** Quantification of 8-week WT and KI sural nerve myelinated fiber densities (n = 4–5 /genotype). **d** Cumulative frequency of axons by diameter in 8-week WT/WT and Q84/Q84 sural nerves. Inset shows comparison of all measured axon diameters between 8-week WT/WT and Q84/Q84 (n = 4-5/genotype). White lines in inset indicate mean. **e** Individual values and linear regressions of 8-week WT/WT and Q84/Q84 sural nerve axon g-ratios plotted against their respective axon diameters (n = 4-5/genotype). **f** Representative immunofluorescent images of intraepidermal nociceptors compared between 8- and 24-week WT/WT and Q84/Q84 hindpaws (scalebar = 50 µm, inset scalebar = 10 µm). **g** Quantification of 8- and 24-week WT/WT and Q84/Q84 intraepidermal fiber densities (n = 5-6/genotype/timepoint). All data are represented as mean ± SD. (c), and (d) inset were analyzed via unpaired Student’s t-tests, (e) was analyzed via simple linear regression, and (g) was analyzed via mixed effects analysis with Bonferroni comparisons between genotypes and timepoints, and (* p < 0.05, ** p < 0.01, **** p < 0.0001).

The integrity of free, unmyelinated epidermal C-fibers is critical for regulated thermal sensation and nociception. Structural damage to these intraepidermal fibers, termed small fiber neuropathy, is a known feature of diabetic neuropathy, fibromyalgia, and CMT1A, and contributes to sensory abnormalities and neuropathic pain [19,23,24,27]. Skin biopsy with immunofluorescent determination of intraepidermal fiber densities is a gold standard technique to track disease progression in neuropathy clinics.

However, this assessment has never been completed in SCA3 patients despite the prevalence of distal limb sensory abnormalities. Thus, we used PGP9.5 immunofluorescence on 8- and 24-week Q84/Q84 and WT/WT hindpaws to examine if small fiber neuropathy is a relevant disease feature in the YACQ84 mouse. Q84/Q84 mice showed reductions in intraepidermal hindpaw fiber densities at both timepoints, demonstrating that fiber loss occurs in the context of full-length human mutant ATXN3 overexpression **(Fig. 2f, g)**. This finding aligns with abnormal Remak bundles- clusters of unmyelinated C-fibers ensheathed by nonmyelinating Schwann cells- observed in 8-week Q84/Q84 sural nerve TEM imaging **(Suppl. Fig. 2b)** and in postmortem SCA3 patients [34].

### Human mutant ATXN3 accumulation in peripheral nervous tissue accompanies sensorimotor axon loss and myelin pathology in Q84/Q84 mice

We also investigated neuropathology in sensorimotor structures that might underlie the MNCV and motor behavior deficits observed in Q84/Q84 mice. The spinal cord and sciatic nerve form a sensorimotor relay responsible for transmitting the motor impulses and sensorimotor feedback that are pivotal for muscle tone, motor coordination, and reflexes, all of which can be compromised in SCA3 [5,24,25,30,31,44,59,73]. Thus, we compared immunohistochemical visualizations of ATXN3 localization between Q84/Q84 and WT/WT lumbar spinal cord and sciatic nerve cross sections at 24 weeks, a timepoint at which Q84/Q84 mice show dysfunctional motor nerve conduction, suppressed locomotion, and delayed reflexes. Q84/Q84 spinal cords showed nuclear ATXN3 accumulation in cells across the dorsal (sensory) and ventral (motor) horns, including in morphologically and immunofluorescent identified motor neurons **(Fig. 3a, Supp** **Fig. 3a,b)**. This pathology was associated with a trend towards significant loss of NeuN+ cells across Q84/Q84 spinal cords **(Supp** **Fig. 3c)**. Q84/Q84 sciatic nerves exhibited ATXN3 staining in the interaxonal space, putatively in Schwann cells, which we also assessed via immunofluorescent visualizations of S100β+ ATXN3 signal **(Fig. 3b, Suppl. Fig 3d)**. Notably, the ATXN3 accumulation in both tissue types recapitulates findings in post-mortem SCA3 patient sural nerves and spinal cords [36,75], as well as neuronal and glial cells in established disease-vulnerable brain structures [20,50,52,57,75].

**Fig 3.**
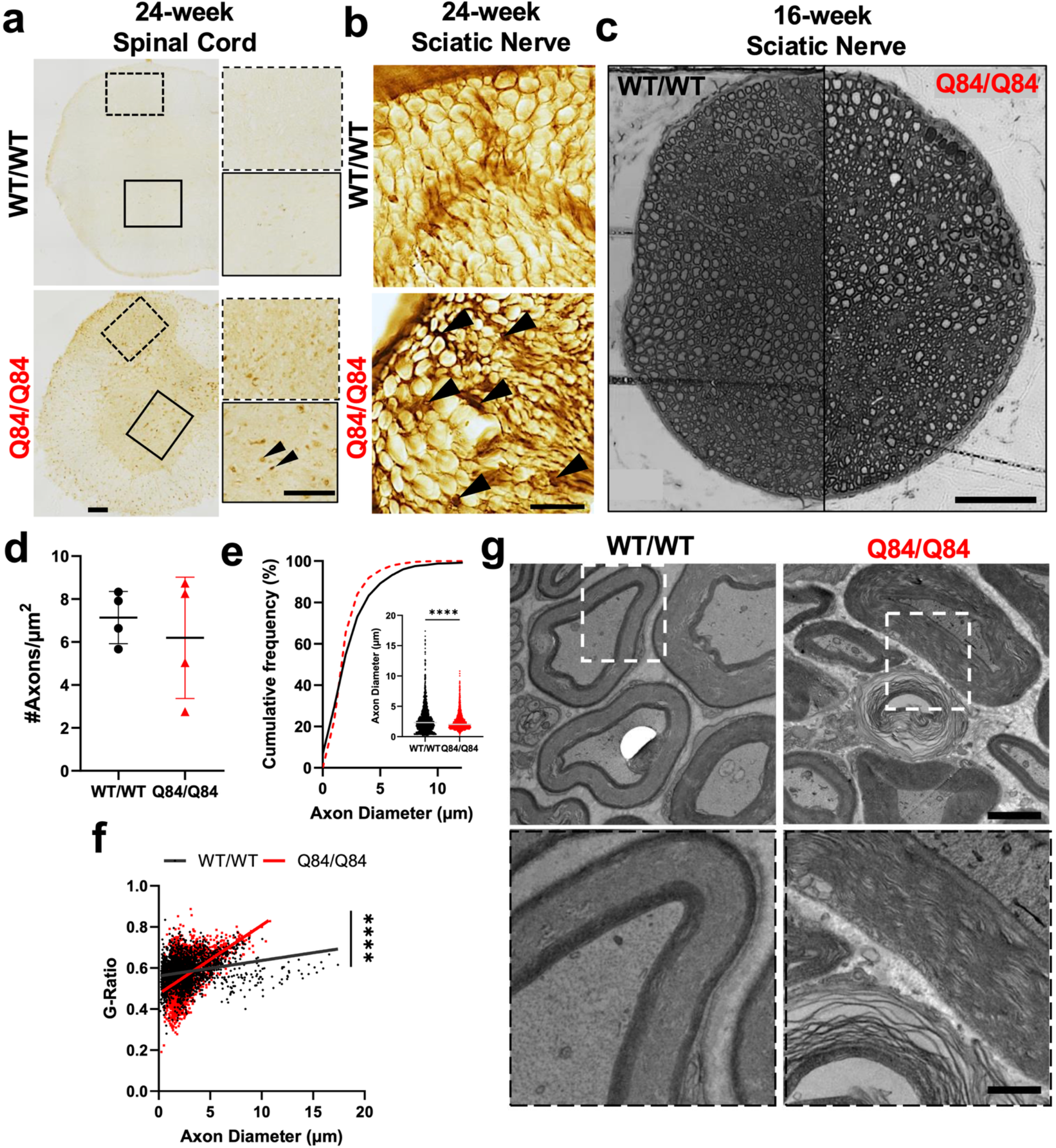
Human mutant ATXN3 accumulation in peripheral nervous tissue accompanies loss of large axons and myelin pathology in Q84/Q84 mice. a Representative images of anti-ATXN3 immunohistochemistry from 24-week WT/WT and Q84/Q84 lumbar spinal cord (scalebar and inset scalebar = 100 µm). Arrowheads indicate morphologically identified motor neurons with ATXN3 accumulation. b Representative images of anti-ATXN3 immunohistochemistry from 24-week WT/WT and Q84/Q84 sciatic nerves (scalebar = 20 µm). Arrowheads indicate sites of ATXN3 accumulation. **c** Representative images of 16-week WT/WT and Q84/Q84 sciatic nerve cross sections showing myelinated fiber density (scalebar = 75 µm). **d** Quantification of 16-week WT/WT and Q84/Q84 sciatic nerve myelinated fiber densities (n = 4/genotype). **e** Cumulative frequency of axons by diameter in 16-week WT/WT and Q84/Q84 sciatic nerves. Inset shows comparison of all measured axon diameters between WT/WT and Q84/Q84 (n = 4/genotype). **(F)** Individual values and linear regressions of 16-week WT/WT and Q84/Q84 sciatic nerve axon g-ratios plotted against their respective axon diameters (n = 4/genotype). **g** Representative transmission electron micrographs of sciatic nerve myelin compaction in 16-week WT/WT and Q84/Q84 sciatic nerves (top row scalebar = 6 µm, bottom row scalebar = 2 µm). All data are represented as mean ± SD. (d) and (e) inset were analyzed via unpaired Student’s t-tests, and (f) was analyzed via simple linear regression (* p < 0.05, **** p < 0.0001).

As mutant ATXN3 accumulation is known to induce dysfunction in disease vulnerable neuronal and glial cell types in the CNS [50,52,64,67], we evaluated if the ATXN3 pathology detected in Q84/Q84 spinal cords and sciatic nerves was associated with overt nerve fiber or myelin degeneration. Luxol Fast Blue and Cresyl Violet staining across multiple levels of the spinal cord in 16-week tissue revealed widespread demyelination **(Suppl. Fig. 4)**. Q84/Q84 sciatic nerve cross sections taken at the same timepoint also showed no overt myelinated fiber loss relative to WT/WT littermates **(Fig. 3c, d)**. Because the sciatic nerve contains a heterogeneous population of sensory and motor axons with distinct size distributions, we quantified axon diameters to determine whether specific fiber populations were differentially affected. Q84/Q84 sciatic nerves exhibited a reduced frequency of large-caliber axons relative to WT/WT, marking a shift toward a smaller fiber composition without a decrease in total myelinated axon number **(Fig. 3e)**. More interestingly, g-ratio analysis of surviving 16-week sciatic nerve fibers revealed size-dependent shifts in Q84/Q84 mice, lower in small axons and higher in large axons, relative to WT/WT **(Fig. 3f)**. The higher g-ratios in larger axons suggests a demyelination of large fibers in Q84/Q84 sciatic nerve which may contribute to blunted MNCVs.Q84/Q84 axons also demonstrated sporadic decompaction pathology characterized by the separation and loosening of Schwann cell-derived myelin lamellae **(Fig. 3g)**, matching impaired Schwann cell myelination seen in mouse models of other peripheral neuropathies [1,26,68]. Consistent with these myelin abnormalities, Q84/Q84 sciatic nerve ultrastructural analysis showed a higher percentage of axonal and myelin pathologies among surviving axons **(Suppl. Fig. 5)**. These myelin abnormalities are consistent with the occurrence of thinly myelinated fibers in SCA3 patient post-mortem peripheral nerves [34,75] and previous work in YACQ84 brains which uncovered demyelination of Q84/Q84 corticospinal tracts at 16 weeks [65,66].

### Bulk RNA sequencing of Q84/Q84 DRG reveals differentially expressed genes and alternative RNA splicing consistent with sensory neuron dysfunction

Transcriptional dysregulation relevant to peripheral neuropathy features has not been systematically analyzed in DRG from SCA3 patients nor models representing human ATXN3 biology, limiting translational understandings of the vulnerable cell populations and mechanisms underlying SCA3 peripheral neuropathy. To address this gap, we completed bulk RNA sequencing on DRG from 24-week WT/WT and Q84/Q84 mice, the latter which recapitulates multiple functional and histopathological aspects of SCA3 sensory neuropathy at this timepoint **(Fig. 1b-d**; **Fig. 2a, f, g)**. RIN values for all DRG samples were greater than or equal to 6.9 and had an average read count of 82,534,919 with a standard deviation of 6,631,370 **(Suppl. Table 4)** (GSE:320100). Principal component analysis (PCA) showed a modest segregation between WT/WT and Q84/Q84 DRG gene expression **(Fig. 4a)**. Accordingly, differential gene expression analysis with a significance threshold of Padj < 0.05 and log2FC > |1.0| revealed 37 upregulated and 169 downregulated genes **(Fig. 4b, Suppl. Table 5)**. To inspect these gene expression differences, we applied weighted gene co-expression network analysis (WGCNA) to detect groups of co-expressed, functionally related gene modules **(Suppl. Fig. 6)**. We identified two significant disease-associated modules in Q84/Q84 DRG–turquoise and black **(Fig. 4c, Suppl. Table 6)**. The top ten significant Gene Ontology (GO) terms from the turquoise module primarily involved monoatomic ion transport and channel activity **(Fig. 4d, Suppl. Table 7)**, consistent with neurotransmission disruptions across multiple rodent models of neuropathy in which altered ion transport generates aberrant signaling patterns in DRG sensory neurons [6,24,79]. Furthermore, Kyoto Encyclopedia of Genes and Genomes (KEGG) pathway analysis revealed enrichment of cholinergic synapse, calcium signaling, glutamatergic synapse, and ion channel-related pathways, further emphasizing disrupted sensory neuron signaling in Q84/Q84 DRG **(Fig. 4d)**. The black module produced extracellular region and cell periphery GO terms **(Fig. 4d, Suppl. Table 7)**. As the DRG comprises a heterogenous mix of molecularly and functionally distinct sensory neuron subtypes alongside glia and immune cells, we mapped genes with significant differentially expressed genes (DEGs) onto a published mouse DRG single-nucleus RNA-seq atlas [61]. We found that DEGs were enriched across multiple sensory neuron subtypes in the DRG **(Fig. 4e)**, indicating that human mutant ATXN3 overexpression induces transcriptional changes within sensory neuron associated genes. To explore further, we investigated genotype differences in expression of sensory neuron subtype signature transcripts **(Fig. 4f)**. Q84/Q84 DRG showed reduced expression of *Trpm8* (cold sensation), various mechanoreceptor transcripts (*SSt, Ntrk2, Th*, and *Mgrprd*), and thermosensitive/nociceptive transcripts (*Calca and Ntrk1*), aligning with the abnormal responses to thermal and mechanical stimuli detected in Q84/Q84 mice **(Fig. 1d,e)**. *Piezo2* (mechanoreceptor), *Trpv1*(thermosensitive/nociceptive), *Pvalb*, and *Ntrk3* (both proprioceptive) were unchanged. These changes were detected in the absence of reductions in overt neuronal signatures **(Fig. 4g)** suggesting Q84/Q84 sensory neuron cell bodies are dysfunctional but not lost at this timepoint. Immune signatures were not upregulated in Q84/Q84 DRG **(Fig. 4h)**, suggesting there is no overt inflammation in the DRG parenchyma. The disparate impact of mutant ATXN3 overexpression across Q84/Q84 sensory neuron subtypes highlights that these neuronal subtypes may be differentially impacted in SCA3, an unsurprising finding given that sensory neuron subpopulations show varied resiliency to damage in nerve injury mouse models of neuropathic pain [13].

**Fig 4.**
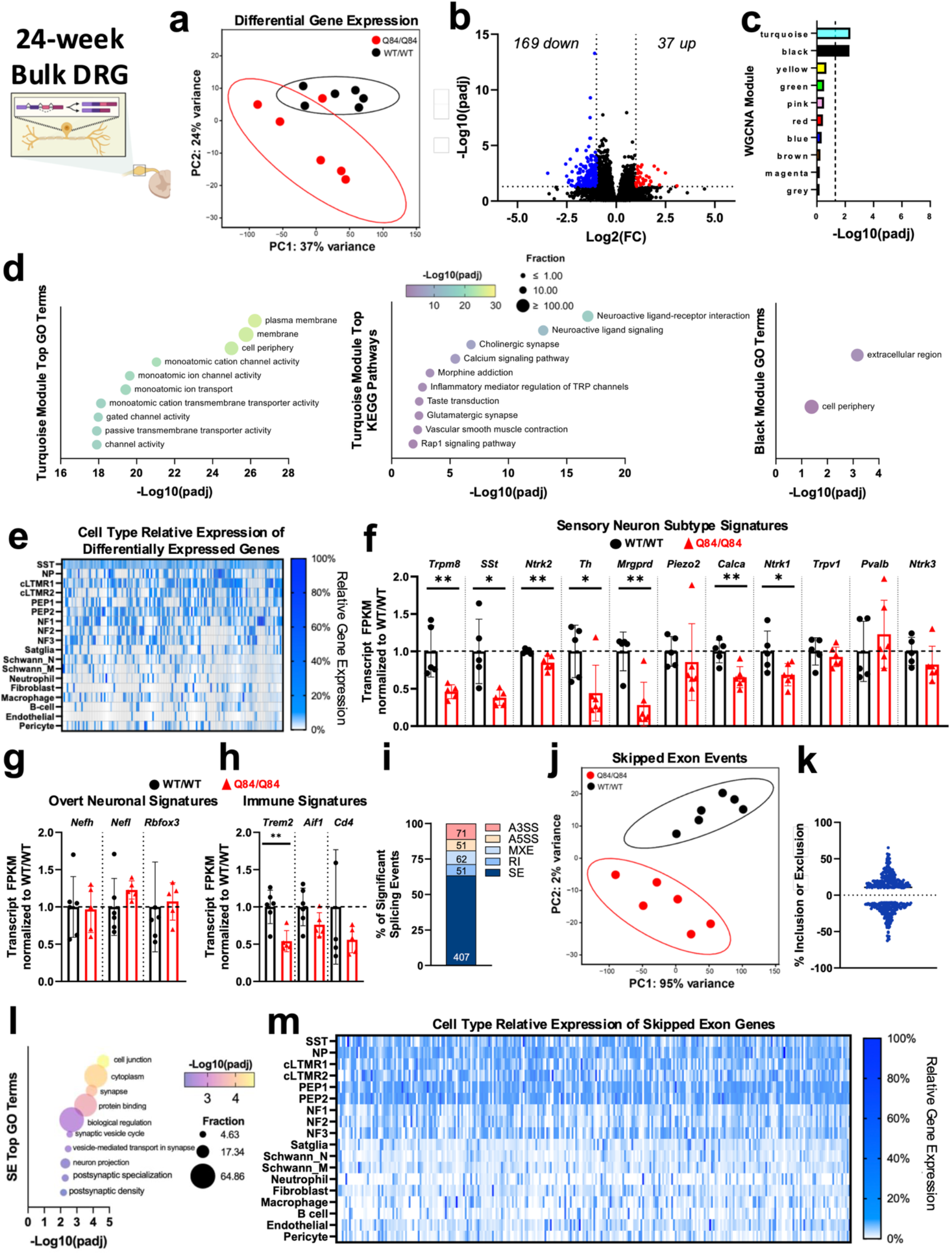
Bulk RNA sequencing of Q84/Q84 DRG reveals differentially expressed genes and alternative RNA splicing consistent with sensory neuron dysfunction. a PCA plot of differential gene expression data from 24-week WT/WT and Q84/Q84 DRG, with ellipses representing 95% confidence intervals. b Volcano plot highlighting upregulated (red) and downregulated (blue) differentially expressed genes in 24-week WT/WT and Q84/Q84 DRG. c Significant Q84/Q84 DRG weighted gene co-expression network analysis (WGCNA) modules. d Top 10 most significant gene ontology (GO) terms turquoise and black WGCNA modules and Top 10 most significant Kyoto Encyclopedia of Genes and Genomes (KEGG) pathways for turquoise module. Fraction depicts the fraction of GO term/KEGG pathway genes included in the dataset. e Heatmap of cell enrichment of 24-week Q84/Q84 DRG differentially expressed genes from cell type expression based on single-nucleus RNA sequencing of mouse DRG [61]. f FPKMs of sensory neuron subtype transcriptional signatures normalized to WT/WT levels compared between 24-week WT/WT and Q84/Q84 bulk DRG. g FPKMs of overt neuron transcriptional signatures normalized to WT/WT levels compared between 24-week WT/WT and Q84/Q84 bulk DRG. h FPKMs of immune transcriptional signatures normalized to WT/WT levels compared between 24-week WT/WT and Q84/Q84 bulk DRG. i Percentage of significantly mis-spliced skipped exon (SE), retained intron (RI), mutually exclusive exons (MXE), alternative 5’ splice site (A5SS), and alternative 3’ splice site (A3SS) events as a proportion of all significant splicing events in 24-week Q84/Q84 and WT/WT DRG datasets, FDR < 0.05, ΔPSI > 10%. j PCA plot of SE events from 24-week Q84/Q84 and WT/WT DRG, with ellipses representing 95% confidence intervals. k Percentage of exon inclusion (positive) or exclusion (negative) for significant SE events. l Top 10 most statistically significant Molecular Function, Biological Processes, and Cellular Compartment GO terms derived from SE events. m Heatmap of cell enrichment of 24-week Q84/Q84 DRG SE events from cell type expression based on single-nucleus RNA sequencing of mouse DRG [61]. All data are represented as mean ± SD. 5 biological replicates were used per genotype in all analyses. Transcript expression in (f), (g) and (h) was analyzed via Student’s unpaired t-tests. SST *= SSt*+ pruriceptors, NP = *Mrgprd+* non-peptidergic nociceptors, cLTMR1 = *Fam19a4+/Th+* C-fiber LTMRs, cLTMR2 *= Fam19a4+/Th-* C-LTMRs, PEP1 = *Tac1+/Gpx3+* peptidergic nociceptors, PEP2 = *Tac1+/Hpca+* peptidergic nociceptors. NF1 and NF2 = *Pvalb*+ proprioceptors, NF3 = *Cadps2+* A*δ*-LTMRs, Satglia = satellite glia, Schwann_N = nonmyelinating Schwann cells, Schwann_M = myelinating Schwann cells.

Previous studies in multiple SCAs have uncovered RNA splicing as a potential disease modulator in pathogenic CNS pathways implicated in ataxia progression [2,20,39,55,69]. In line with this, our lab recently found significant splicing dysregulation in DRG from late-stage SCA3 KI mice, emphasizing alternative splicing’s role as a potential disease mechanism underlying sensory neuron contributions to SCA3 sensory neuropathy [49]. To gain insight into human mutant ATXN3-specific contributions to DRG RNA splicing, we further assessed the 24-week DRG RNA sequencing data and identified 642 alternatively spliced events (FDR < 0.05 and |PSI| > 0.1) in Q84/Q84 mice, with skipped exon (SE) events being the most common **(Fig. 4i)**. PCA of SE events **(Fig. 4j)** showed superior separation between genotypes relative to differential gene expression **(Fig. 4a)**, highlighting the importance of investigating splicing biology in this disease context. We compared distributions of exon inclusion and exclusion events across all SE events and found no bias **(Fig. 4k)**. GO analysis of Q84/Q84 DRG SE events included multiple terms implicating sensory neurons as focal sites of splicing dysregulation, such as synapse, synaptic vesicle cycle, vesicle-mediated transport in synapse, neuron projection, postsynaptic specialization, and postsynaptic density **(Fig. 4l, Suppl. Table 8)**. Upon inspecting SE events constituting these GO terms, we identified mis-splicing in *Ntf3* (mean PSI: WT/WT = 83.23, Q84/Q84 = 52.10, FDR = 0.0082) and *Nrcam* (mean PSI: WT/WT = 89.05, Q84/Q84 = 78.72, FDR = 3.75-07), genes of which mis-splicing have been shown to modulate neuropathic phenotypes in DRG from peripheral injury-induced neuropathic rodent models [43,72]. Additionally, we found mis-splicing in *Ank2* (mean PSI: WT/WT = 45.40, Q84/Q84 = 13.63, FDR = 0.00092), which has been proposed as a critical membrane organizer for mechanoreceptive and nociceptive axons, corresponding to the loss of myelinated fibers and nociceptive nerve endings observed in Q84/Q84 mice [21]. *Dnm2* (mean PSI: WT/WT = 71.41, Q84/Q84 = 91.25, FDR = 0.00039), a gene in which mutations are directly related to myelin-related endocytosis defects in dominant-intermediate CMT subtype B, was also mis-spliced [71]. Given the pronounced representation of sensory neuron-related SE events in Q84/Q84 DRG, we again mapped genes with significant SE events onto a published mouse DRG single-nucleus RNA-seq atlas [61] These genes were associated with multiple sensory neuron subtypes (**Fig. 4m**), indicating that human mutant ATXN3 overexpression is associated with splicing alterations in sensory neuron-associated genes. Taken together, our differential gene expression and splicing dysregulation findings indicate that these sensory neuron subtype-specific vulnerabilities to mutant ATXN3 pathology may potentially underlie associated impairments of selectively impaired sensory modalities in SCA3 patients.

### Bulk RNA sequencing of Q84/Q84 sciatic nerves uncover overt axon transcript loss and inflammation without substantial splicing dysregulation

Given that pathological changes in many peripheral neuropathies emerge within distal nerve projections prior to overt dysfunction [8,18,24], we completed bulk RNA sequencing from WT/WT and Q84/Q84 sciatic nerves at 24 weeks. RIN values for all sciatic nerve samples were greater than 7.0 and had an average read count of 91,786,761 with a standard deviation of 5,374,919 **(Suppl. Table 9)** (GSE: 333511). PCA analysis revealed a modest separation by genotype **(Fig. 5a)**, and DEG analysis defined 120 downregulated and 182 upregulated genes at a significance threshold of Padj < 0.05 and log2FC > |1.0| **(Fig. 5b, Suppl. Table 10)**. To determine the cellular processes underlying these transcriptional changes, we first mapped DEGs to an injured sciatic nerve expression atlas (iSNAT) [81]. DEGs did not clearly enrich for any specific cell population, including Schwann cells **(Suppl. Fig. 7a)**. Consistent with this observation, we found intact expression of myelin-related transcripts *Mag, Pmp22, Mpz*, and *Mbp* **(Suppl. Fig. 7b)**, suggesting that transcriptional alterations were not driven by broad Schwann cell dysfunction. To investigate axonal transcriptional differences, we again looked at overt axon signatures and found marked reductions in *Nefh* and *Nefl* expression **(Fig. 5c)**, indicative of distal axonal loss. These findings align with the loss of both myelinated and unmyelinated sensory fibers observed histologically **(Fig. 2b-d,f,g)** and contrast with the preserved expression of global neuronal health markers in Q84/Q84 DRG tissue **(Fig. 4g)**, supporting a model in which distal axonal degeneration precedes widespread neuronal loss. To further characterize disease-associated transcriptional programs, we performed WGCNA and identified two significant disease-associated modules- green and yellow **(Fig. 4d, Suppl. Fig 7c, Suppl. Table 11)**. The most significant GO terms in the green module involved extracellular signaling, cell adhesion, organ development, and nervous system development, while the yellow module’s GO terms were heavily related to sterol biosynthesis, matching cerebellar lipid dysregulation previously defined in post-mortem SCA3 patients and 16-week Q84/Q84 mice **(Fig. 4e, Suppl. Table 12)** [60]. Given the established contribution of neuroinflammation to peripheral neuropathy [24], we further interrogated inflammation-related GO terms within the green module. Across cytokine binding, inflammatory response, and macrophage activation involved in immune response GO terms, we identified upregulation of *Trem2, Aif1*, and *Cd4* transcripts in Q84/Q84 sciatic nerves **(Fig. 5f)**. This, along with immunofluorescent validation of increased Iba1+ macrophage signal in 24-week Q84/Q84 longitudinal sciatic nerves, supports the presence of local immune-associated response that coincides with the axonal degeneration and demyelination observed by TEM **(Fig. 2c, Suppl. Fig 2, Suppl. Fig 5,** **Fig. 5g,h)**. Additionally, several neurotransmission-related transcripts represented within synaptic signaling GO terms of the yellow module were dysregulated **(Suppl. Fig 7d)**, implying perturbed communication among surviving nerve fibers. To assess whether degeneration preferentially affected specific sensory neuron populations, we compared sensory neuron subtype signatures between genotypes. Several subtype-defining transcripts exhibited very low read abundance in sciatic nerve samples, limiting confidence in their quantitative interpretation.

**Fig 5.**
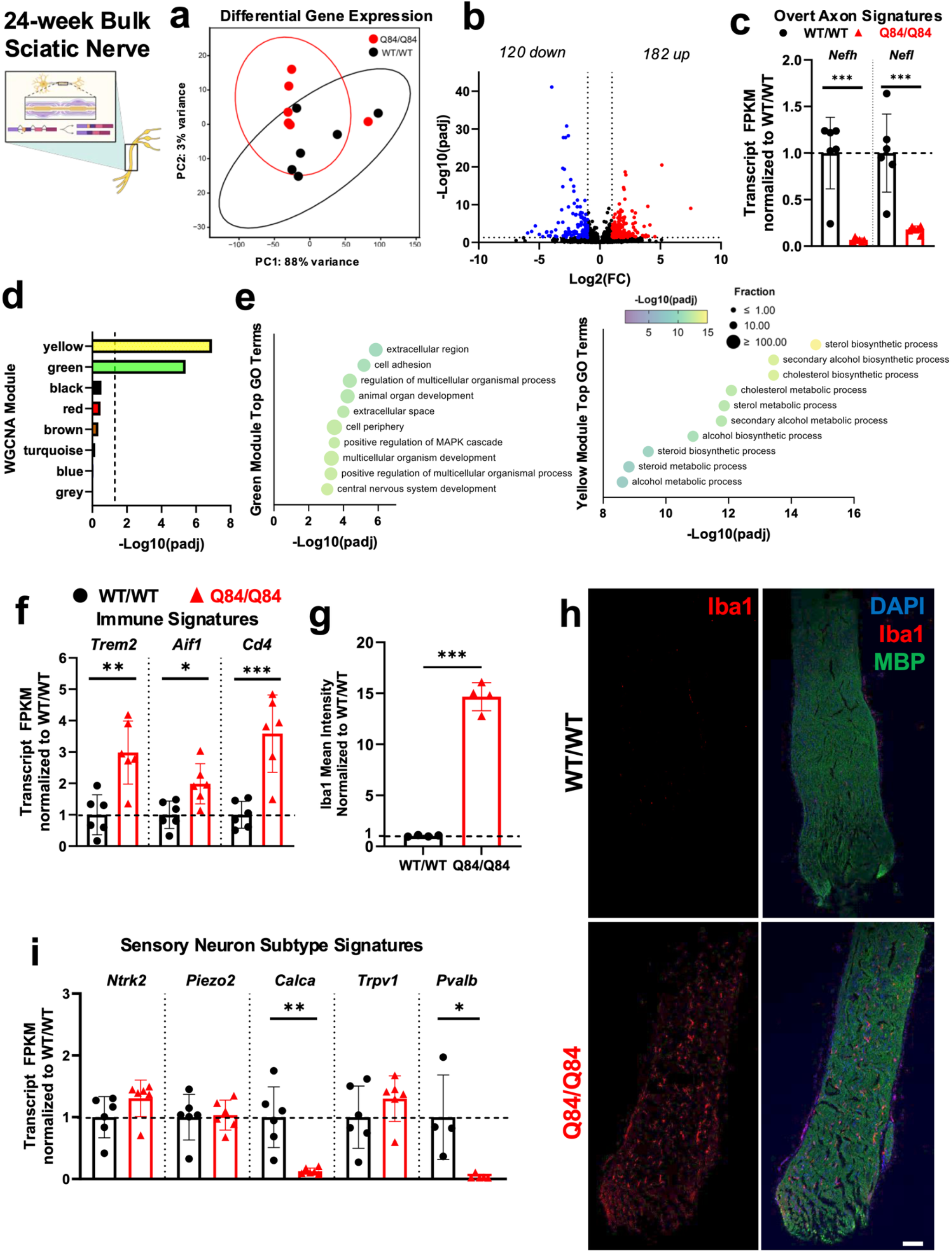
Bulk RNA sequencing of Q84/Q84 sciatic nerves uncovers overt axon transcript loss and inflammation without substantial splicing dysregulation. **a** PCA plot of differential gene expression data from 24-week WT/WT and Q84/Q84 sciatic nerves, with ellipses representing 95% confidence intervals. **b** Volcano plot highlighting upregulated (red) and downregulated (blue) differentially expressed genes in 24-week WT/WT and Q84/Q84 sciatic nerves. **c** FPKMs of overt axonal signatures normalized to WT/WT levels compared between 24-week WT/WT and Q84/Q84 bulk sciatic nerves. d Significant disease-associated weighted gene co-expression network analysis (WGCNA) modules. **e** Top 10 most statistically significant gene ontology terms in green (left) and yellow (right) WGCNA modules. Fraction defines the fraction of genes that are differentially expressed within each GO term. **f** FPKMs of immune signatures normalized to WT/WT levels compared between 24-week WT/WT and Q84/Q84 bulk sciatic nerves. **g** Quantification of integrated signal densities of Iba1+ immunoreactive macrophages normalized to area compared between 24-week WT/WT and Q84/Q84 longitudinal sciatic nerve sections. **h** Representative images of Iba1+ immunoreactivity in 24-week WT/WT and Q84/Q84 longitudinal sciatic nerve sections (Scalebar = 100 µm). **i** FPKMs of sensory neuron subtype transcriptional signatures normalized to WT/WT levels compared between 24-week WT/WT and Q84/Q84 bulk sciatic nerves (n = 4/genotype). All data are represented as mean ± SD. 6 biological replicates were used per genotype in bulk analyses. Transcript expression in (c), (f), and (g) was analyzed via Student’s unpaired t-tests.

Therefore, raw FPKM values are presented in a supplemental figure rather than the normalized expression analysis shown in Figure 4g **(Suppl. Fig 7e)**. Among the subtype markers with sufficient expression for robust analysis, only *Calca* and *Pvalb* were significantly reduced in Q84/Q84 sciatic nerves, consistent with the loss of distal nociceptive C fibers and large myelinated fibers in these mice **(Fig. 2b-d,f,g)**. Although bulk sciatic nerve RNA sequencing cannot definitively distinguish sensory from motor axonal contributions, the presence of sensory-associated transcripts, together with sensory electrophysiological, behavioral, and histological phenotypes, supports a prominent sensory axon contribution. Finally, the identification of widespread splicing dysregulation in Q84/Q84 DRG prompted us to assess whether similar alternative splicing changes were present distally in axonal projections within the sciatic nerve. In contrast to the significant alternative splicing events detected in Q84/Q84 DRG **(Fig. 5h)**, only eight significant splicing events were found in Q84/Q84 sciatic nerves **(Suppl. Fig. 7f)**, further indicating that genotype-associated splicing differences in sciatic nerve were limited in this dataset.

## Discussion

Our findings establish the YACQ84 mouse as a robust model of SCA3-associated peripheral neuropathy. YACQ84 mice recapitulate several clinically relevant features of peripheral nerve involvement, including impaired sensorimotor nerve conduction, reduced mechanosensation and reflexive responses, nuclear accumulation of mutant ATXN3 within peripheral tissues, myelination abnormalities, and degeneration of sensory projections. These functional and pathological changes were accompanied by transcriptional dysregulation in sciatic nerves and DRG, with the latter also displaying substantial splicing abnormalities. Together, these findings indicate that overexpression of human mutant ATXN3 disrupts multiple peripheral nervous system compartments and produces robust neuropathy phenotypes suitable for future mechanistic and therapeutic studies.

The YACQ84 mouse model offers important translational value because it expresses full-length human mutant ATXN3, enabling a clinically relevant in vivo platform for preclinical SCA3 studies, particularly those evaluating ATXN3-lowering strategies against the human disease transcript or protein [16,38,53,61,65,76]. While no model fully captures all aspects of human disease, comparison with the recently characterized SCA3 KI model highlights the complementary strengths of available mouse models [49,60]. KI mice retain endogenous murine *Atxn3* expression while expressing the mutant *Atxn3* allele in the heterozygous state, faithfully modeling the predominantly heterozygous *ATXN3* mutation found in SCA3 patients. This model also exhibits CMAP reductions and behavioral phenotypes that more closely parallel motor nerve involvement in patients, making it well suited for studies of motor axon dysfunction and endogenous mutant *Atxn3* biology [49]. YACQ84 mice, which transgenically overexpress human mutant ATXN3, display robust nerve conduction deficits, sensory behavioral abnormalities, sensory projection degeneration, and pronounced DRG transcriptional and splicing dysregulation, supporting their use as a model to investigate sensory neuron pathology, sensory neuropathy mechanisms, and ATXN3-directed therapeutic strategies.

The transcriptional dysregulation identified in DRG and sciatic nerves provide insight into the cellular mechanisms underlying peripheral neuropathy in YACQ84 mice. Differential gene expression relating to sensory neuron functional identity, ion channel activity, and neuronal signaling within the DRG supports the hypothesis that sensory neurons are particularly vulnerable to mutant human ATXN3-mediated dysfunction, consistent with the observed electrophysiological and histological sensory pathology. These findings also align with our work in the conditional KI mouse model, which established sensory neuron mutant ATXN3 pathology as the primary driver of SCA3 peripheral neuropathy [49]. Notably, transcriptional dysregulation in the sciatic nerve was dominated by signatures related to sensory axonal degeneration and inflammation, despite relatively modest evidence of neuronal cell body loss in the DRG, suggesting that distal axonal pathology may emerge prior to overt degeneration of sensory neuron cell bodies. Furthermore, the identification of widespread alternative splicing abnormalities in late-stage Q84/Q84 DRG raises the question if RNA splicing defects manifest earlier in disease, and, if so, contribute to peripheral nervous system dysfunction in SCA3, as has been proposed for disease-vulnerable central nervous system structures [20,69]. Together, these findings support a model in which mutant ATXN3-induced sensory neuron dysfunction and splicing dysregulation are associated with distal axon degeneration and peripheral neuropathy-associated sensory abnormalities.

The establishment of a reproducible peripheral neuropathy phenotype in YACQ84 mice enables opportunities for assessment of novel therapeutic strategies directed at the peripheral nervous system. Because mutant ATXN3 accumulation was detected within peripheral tissues alongside functional and structural abnormalities, genetic silencing strategies aimed at lowering ATXN3 expression may provide meaningful rescue of peripheral neuropathy phenotypes. Importantly, *Atxn3* Knock-Out mice with homozygous deletions of the endogenous *Atxn3* gene are overtly phenotypically normal with no detectable sensorimotor abnormalities, supporting the potential safety of mutant ATXN3-lowering approaches [49]. Intracerebroventricular injections of anti-ATXN3 and anti-CAG ASOs have already shown promise in alleviating multiple CNS neuropathologies and motor impairments in SCA3 mouse models [38,51,65,69]. ASO delivery by this route can also reach target DRG sensory neurons, a cell type in which mutant ATXN3 expression is necessary to drive sensory peripheral neuropathy phenotypes in an SCA3 conditional KI mouse [49,63]. However, prior ASO studies in SCA3 mice have not directly examined ATXN3 suppression in DRG sensory neurons or evaluated peripheral neuropathy endpoints, leaving open the possibility that improvements in sensorimotor behaviors, such as balance beam performance, may have been mediated by alleviating pathology in peripheral sensory neurons. Alternatively, adeno-associated virus-based RNA interference (AAV-RNAi), which enables long-term, targeted gene suppression after a single administration, is a promising therapeutic approach in clinical trials for other inherited neuropathies and polyQ diseases and has shown promise in suppressing ATXN3 in both in vitro and in vivo models of SCA3 [3,4,16,48]. Future studies should assess the therapeutic efficacy of these mutant ATXN3 lowering strategies in attenuating or reversing the peripheral neuropathy features characterized here in the YACQ84 mouse.

Several limitations of this study should also be acknowledged. Histopathology and transcriptomic studies were not sufficiently powered to formally evaluate sex effects. Technical limitations of animal size prior to 8 weeks-of-age restricted our ability to comprehensively define the onset of peripheral nerve dysfunction, particularly for SNAP deficits. The robust SNAP deficits observed in Q84/Q84 mice may reflect high mutant ATXN3 dosage, consistent with evidence that increased mutant ATXN3 burden can accelerate SCA3 onset and severity [51,53]. Future comparison with hemizygous YACQ84 mice could help define how transgene dosage influences neuropathy onset and progression in this model [3,4]. Comprehensive neuropathic pain phenotyping was also not performed in this study, despite pain representing an important clinical feature in some patients with peripheral neuropathy [25,41].

Future studies incorporating spontaneous pain behaviors such as recording ultrasonic vocalizations, analyzing facial grimacing, gait analysis, and/or the conditioned place preference tasks will be necessary to fully characterize sensory dysfunction in this model [46,56]. Toward interpretation of sensory abnormalities, the coexistence of reduced intraepidermal fiber density and increased thermal sensitivity in Q84/Q84 mice may initially appear paradoxical. However, intraepidermal nerve fiber density provides a structural measure of cutaneous innervation and does not necessarily reflect the functional state of surviving sensory afferents. Reduced IEFD has been documented in patients with painful sensory neuropathies, and the extent of small fiber loss does not consistently predict sensory sensitization [24]. Thus, one possibility is that degeneration of epidermal sensory fibers occurs alongside functional sensitization of surviving nociceptors. Determining whether surviving sensory neurons exhibit altered excitability will be important for establishing the mechanisms underlying this phenotype. Finally, while transcriptomic analyses identified widespread dysregulation within DRG and sciatic nerves, bulk tissue sequencing cannot resolve cell type-specific transcriptional changes. Application of single-cell or spatial transcriptomic approaches could be utilized in future studies to identify the precise cellular drivers of peripheral nerve pathology in SCA3.

Collectively, these findings establish YACQ84 mice as a robust and translationally relevant model of SCA3 peripheral neuropathy. By recapitulating key electrophysiological, behavioral, histopathological, and molecular features of disease **(Fig. 6)**, particularly within sensory neurons, this model provides a valuable platform for mechanistic investigation and therapeutic development targeting peripheral neuropathy in SCA3.

**Fig 6.**
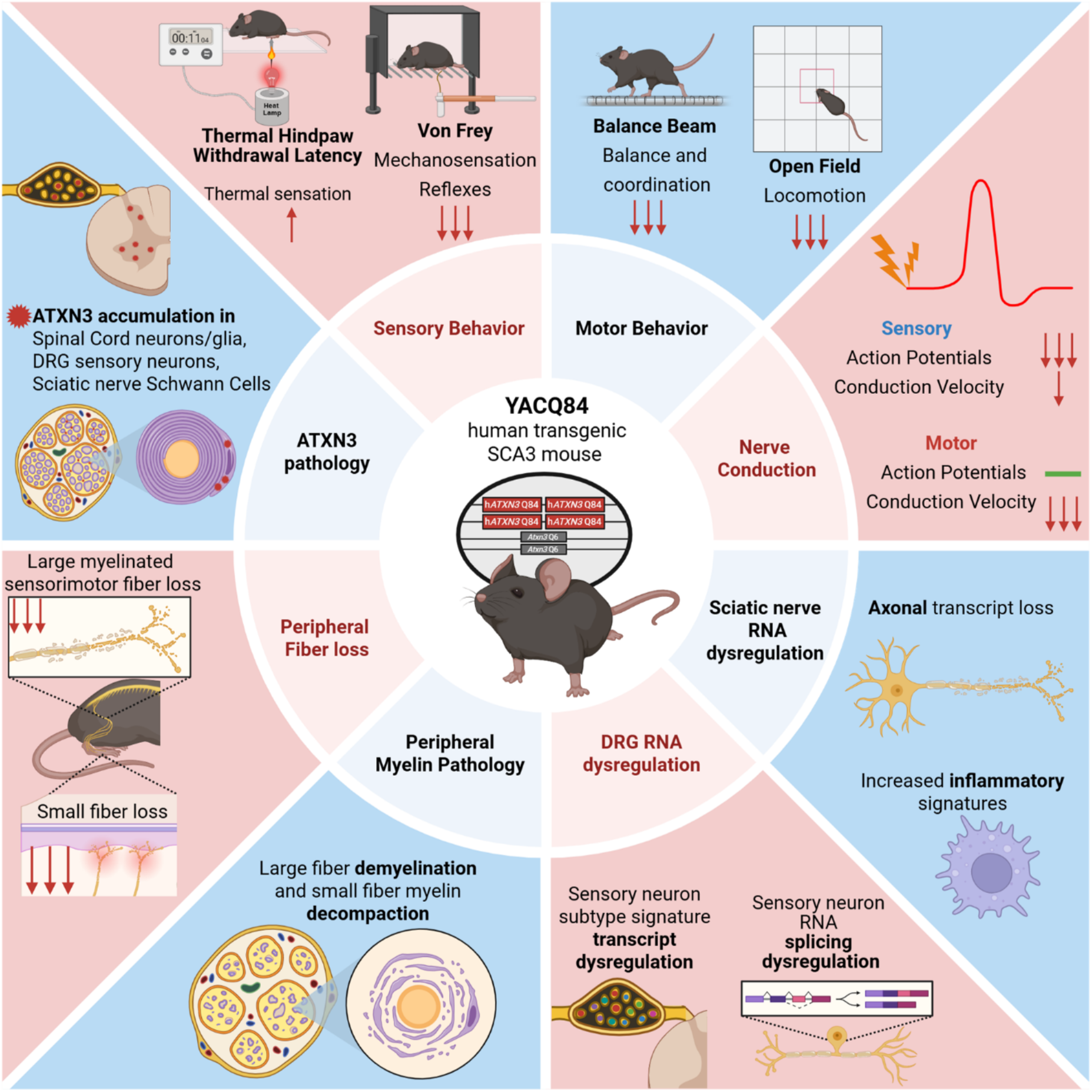
The YACQ84 mouse model recapitulates key electrophysiological, behavioral, histopathological, and transcriptional features of SCA3-related peripheral neuropathy driven by human mutant *ATXN3*. Summary of key peripheral neuropathy features in the YACQ84 mouse model of SCA3.

## Acknowledgements

We would like to thank the staff at University of Michigan’s Microscopy Core for technical support/training and Sabrina Jarrah and Alexa Putka for mouse colony assistance. Library prep and next-generation sequencing was carried out in the Advanced Genomics Core at the University of Michigan. Figure schematics were created in BioRender.

## Ethics approval and consent to participate

Animal procedures were conducted in accordance with the United States Public Health Service’s Policy on Humane Care and Use of Laboratory Animals and approved by the University of Michigan Institutional Animal Care and Use of Laboratory Animals.

## Consent for publication

Not applicable.

## Data Availability

All data associated with this study are present in the paper and Supplementary Material. Versions of figures with individual data points displayed are available upon request. Raw data images files are available at DANDI: 001875, https://dandiarchive.org/dandiset/001875/draft. RNA sequencing data is available in following online repositories: GSE: 320100 and GSE: 333511.

## Contributions

Conceptualization: J.P.M., H.S.M.; Methodology: J.P.M., J.H, J.E, H.S.M.; Formal analysis: J.P.M, J.E.; Investigation: J.P.M., J.H., J.E., M.S., A.N., G.G.G., V.I.S.; Writing-original draft: J.P.M., H.S.M.; Writing-reviewing and editing: J.P.M., J.H, J.E, M.S., A.N., G.G.G, V.I.S., H.S.M.; Funding Acquisition: J.P.M, H.S.M., Supervision: H.S.M.

