## Supplement for "Multimodal characterization of sensorimotor peripheral neuropathy in a preclinical mouse model of SCA3"

### SUPPLEMENTARY MATERIAL

#### Methods

##### *Open field*

All open field assessments were performed longitudinally at 8, 16, and 24 weeks-of-age in WT/WT and Q84/Q84 mice. Open Field tests were conducted in a photobeam open field apparatus (San Diego Instruments, San Diego, CA). Exploratory behavior rearing was assessed by measuring the number of z-axis beam breaks, as previously described [51]. The time that mice spent in the open field center was divided by the time spent in the periphery to assess anxiety.

##### *Hindlimb Clasping*

In the hindlimb clasping task, 24-week-old mice were held upside down by the base of the tail and suspended immediately above the roof of their home cage for a period of at least 10 seconds across two trials, as previously described [49]. Mice were given approximately one minute of rest in between trials. Trials were recorded for later quantification, in which hindlimb clasping scores were assigned according to the following criteria: 0 - No hindlimb clasping; 1 – one hindlimb clasped for less than 50% of the time; 2 – clasping one hindlimb for at least 50% of the time; or 3 - clasping both hindlimbs at least 50% of the time.

##### *Luxol Fast Blue and Cresyl Violet staining*

Slides with paraffin-embedded spinal cord cross sections were rinsed in xylene and ethanol before overnight incubation in 0.1% Luxol Fast Blue Solution (B1358, Matheson Coleman & Bell) in 95% ethanol and acetic acid at room temperature. Slides were then rinsed with ethanol and distilled water before a 10 minute incubation in 0.1% Cresyl Violet (405760025, Acros Organics) in distilled water and acetic acid at 57°C. After subsequent ethanol and xylene rinses, slides were coverslipped with DPX mounting medium (13510, Electron Microscopy Sciences). Tissue was imaged on an Olympus DP71 microscope.

### Figures

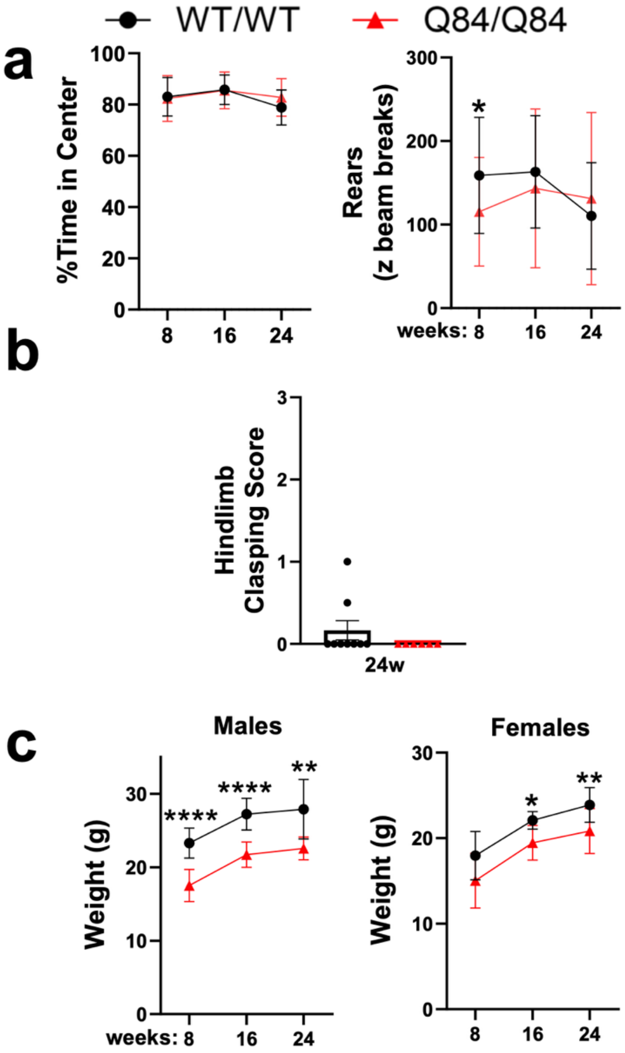


**Fig S1. Human mutant ATXN3 overexpression induces reduced body weight without evident impairments in rearing behavior, anxiety, or joint position in Q84/Q84 mice.** **a** Open field rears and % time spent in the center of the open field assessed in 8-, 16-, and 24-week WT/WT and Q84/Q84 mice (n = 16–26/genotype/timepoint). **b** Hindlimb clasping scores obtained in 24-week WT/WT and Q84/Q84 mice (n = 5–8/genotype). **c** Male and female body weight measured in 8-, 16-, and 24-week WT/WT and Q84/Q84 mice (n = 7–12/genotype/timepoint/sex). All data are represented as mean ± SD. (a) and (c) were analyzed via mixed effects analysis with Bonferroni comparisons between genotypes (* $p < 0.05$, ** $p < 0.01$, **** $p < 0.0001$) and timepoints, while (b) was analyzed with Student’s unpaired t-test.

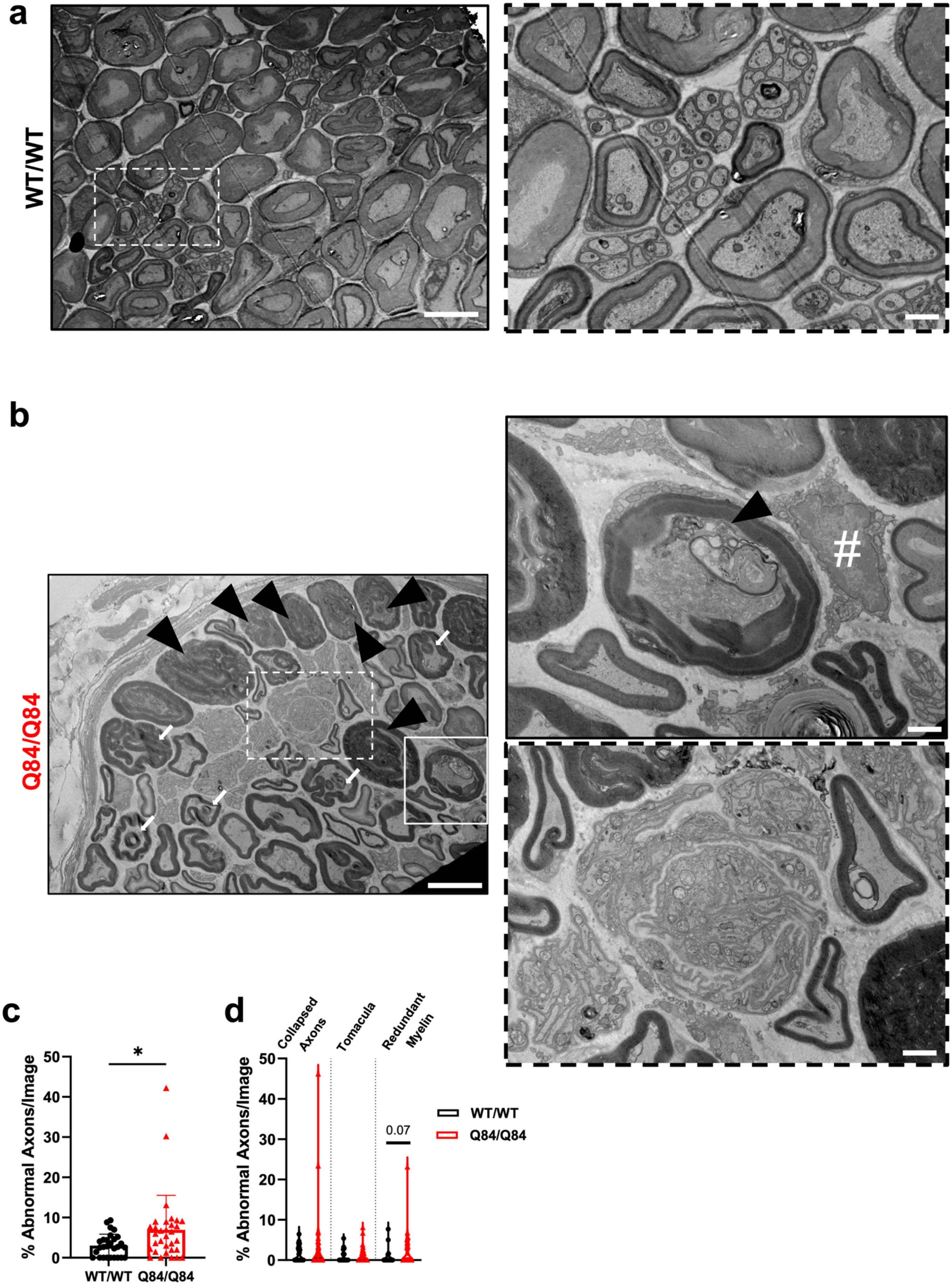

a
WT/WT
b
Q84/Q84
#
c
% Abnormal Axons/Image
50
40
30
20
10
0
*
WT/WT
Q84/Q84
d
% Abnormal Axons/Image
50
40
30
20
10
0
Collapsed Axons
Tomacula
Redundant Myelin
0.07
WT/WT
Q84/Q84

**Fig S2. Pathological features in 8-week Q84/Q84 sural nerves.**

**a** Representative transmission electron micrographs of healthy WT/WT sural nerve (scalebar = 6 µm, inset scalebar = 1 µm). **b** Q84/Q84 sciatic nerve showing multiple degenerating axons (arrowheads) and redundantly myelinated axons (arrows) (scalebar = 6 µm). Solid line inset highlights axon with redundant myelination and organelle accumulation (arrowhead) alongside an engulfing macrophage (hashtag). Dashed line inset shows disorganized Remak bundles with organelle accumulations (scalebar = 1 µm). **c** Percentage of axonal and myelin pathologies in all quantified axons per image compared between 8-week WT/WT and Q84/Q84 sural nerves (n = 4-5/genotype). **d** Percentage of a subset of specific axon and myelin pathologies per image derived from total abnormal axons depicted in (c) (n = 4-5/genotype). Data represented as mean ± SD and analyzed via Student’s unpaired t-test (* $p < 0.05$).

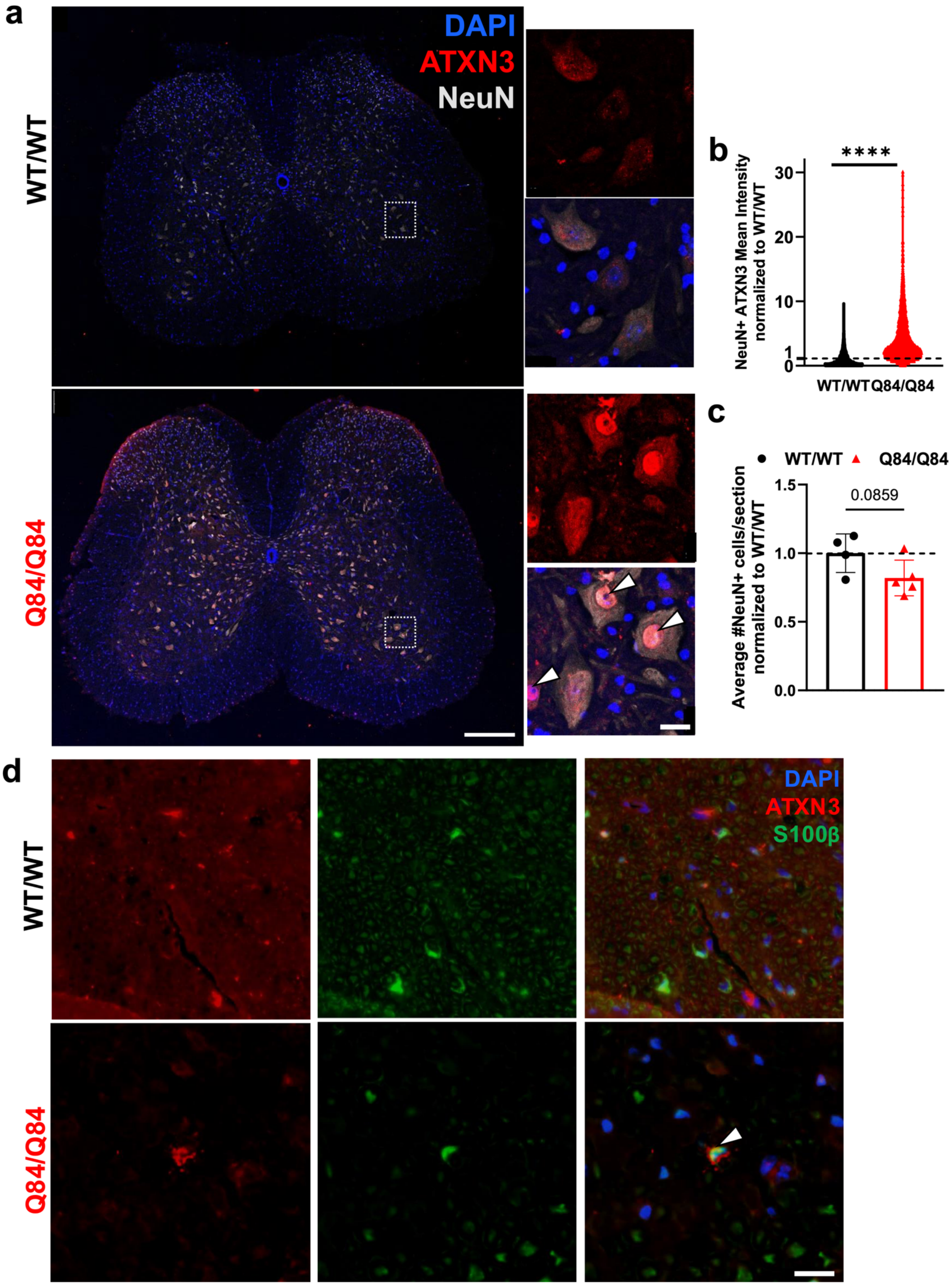

a
WT/WT
DAPI
ATXN3
NeuN
Q84/Q84
b
NeuN+ ATXN3 Mean Intensity normalized to WT/WT
30
20
10
1
0
****
WT/WT
Q84/Q84
c
WT/WT
Q84/Q84
Average #NeuN+ cells/section normalized to WT/WT
1.5
1.0
0.5
0.0
0.0859
d
WT/WT
DAPI
ATXN3
S100β
Q84/Q84

**Fig S3. Immunofluorescent assessments of ATXN3 pathology in 24-week YACQ84 lumbar spinal cord and sciatic nerve cross sections.** **a** Representative images of NeuN and ATXN3 immunofluorescence signal in 24-week WT/WT and Q84/Q84 lumbar spinal cord sections (scalebar = 200 µm, inset scalebar = 20 µm). **b** Quantification of mean ATXN3 intensity in NeuN+ cells from whole WT/WT and Q84/Q84 lumbar spinal cord sections normalized to WT/WT average (WT/WT $n = 4$ mice, 5021 cells; Q84/Q84 $n = 5$ mice, 5144 cells). **c** Quantification of the average number of NeuN+ cells in whole WT/WT and Q84/Q84 lumbar spinal cords averaged across two sections and normalized to WT/WT average (WT/WT $n = 4$ mice, Q84/Q84 $n = 5$ mice). **d** Representative images showing ATXN3 and S100β immunofluorescence signal in 24-week WT/WT and Q84/Q84 sciatic nerve cross sections (Scalebar = 20 µm). Dashed lines indicate WT/WT average normalization value of 1.0 in (b) and (c). Data represented as mean ± SD and analyzed via Student’s unpaired t-test (**** $p < 0.0001$).

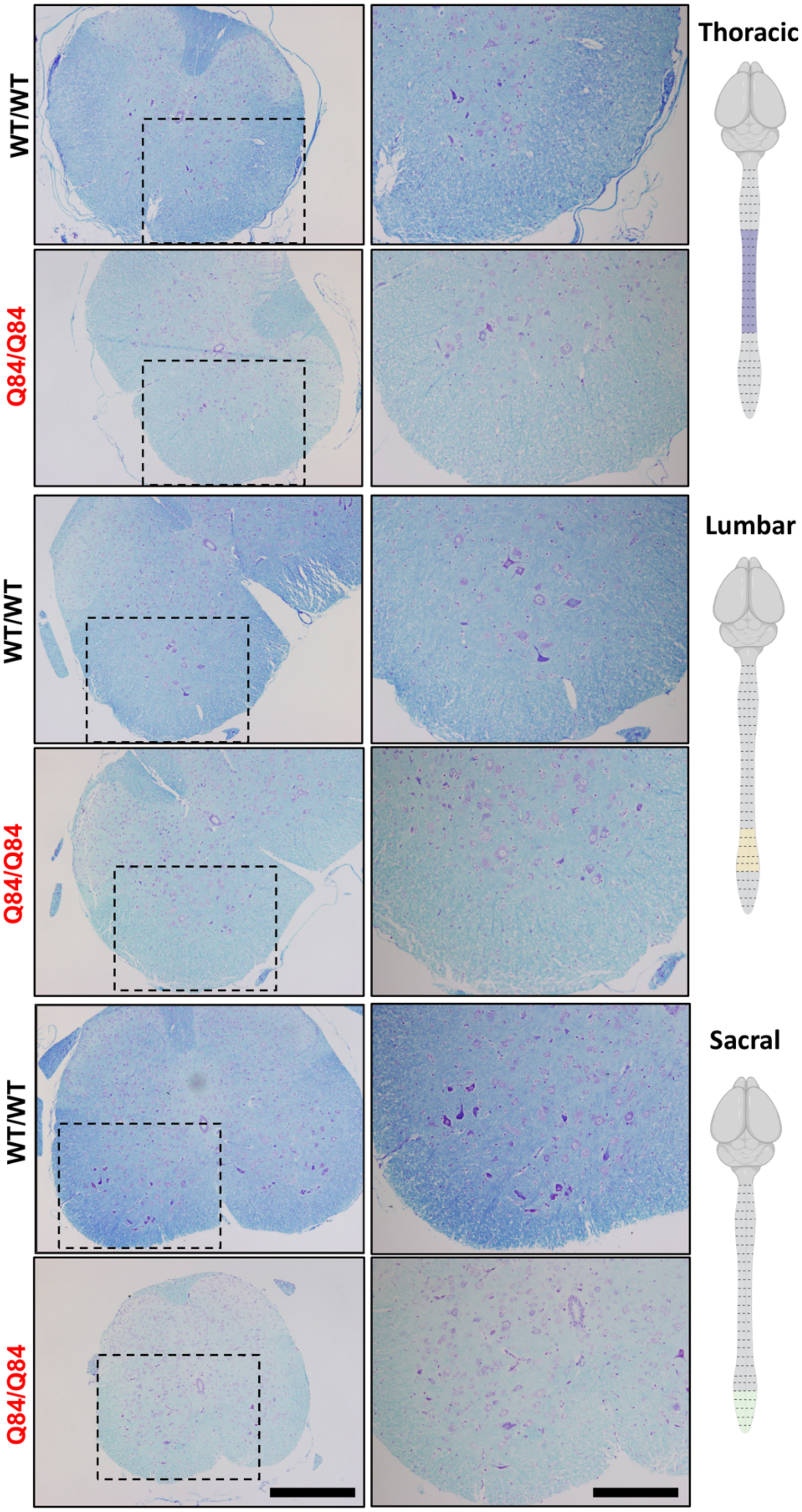


**Fig S4. Luxol Fast Blue and Cresyl Violet staining of 16-week Q84/Q84 spinal cords show overt demyelination without neuronal loss across thoracic, lumbar, and sacral levels.** Representative images of 16-week WT/WT and Q84/Q84 thoracic, lumbar, and sacral spinal cord sections treated with Luxol Fast Blue and Cresyl Violet to visualize myelin and cell bodies, respectively (scalebar = 500 µm). Insets show higher magnification of ventral horn of the spinal cord (scalebar = 250 µm).

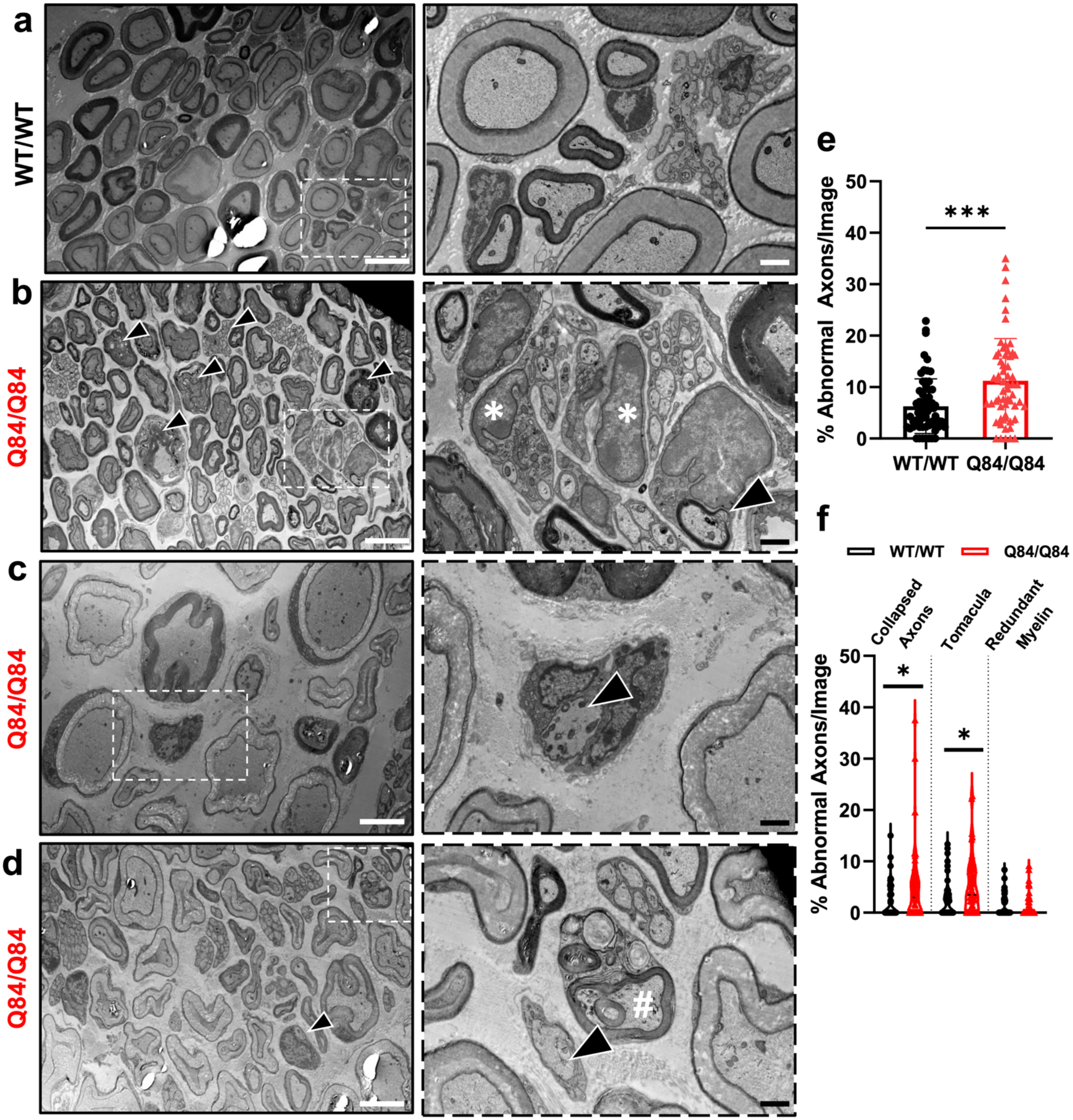



**Fig S5. Pathological features in 16-week Q84/Q84 sciatic nerves.**

**a** Representative transmission electron micrographs of healthy WT/WT sciatic nerves (scalebar = 6 µm, inset scalebar = 1 µm). **b** Q84/Q84 sciatic nerve showing multiple degenerating axons (arrowheads, scalebar = 6 µm). Inset shows actively demyelinating axon (arrowhead) and Schwann cells engulfing disorganized unmyelinated axons (asterisks, scalebar = 1 µm). **c** Q84/Q84 sciatic nerve (scalebar = 6 µm) with inset highlighting demyelinated axon (arrowhead, scalebar = 1 µm). **d** Q84/Q84 sciatic nerve (scalebar = 6 µm) with inset showing demyelinated axon (arrowhead) and axonal sprout with redundant intra-axonal myelination (scalebar = 1 µm). **e** Percentage of axonal and myelin pathologies in all quantified axons per image compared between 8-week WT/WT and Q84/Q84 sural nerves (n = 4-5/genotype). **f** Percentage of a subset of specific axon and myelin pathologies per image derived from total abnormal axons depicted in (e) (n = 4-5/genotype). Data represented as mean ± SD and analyzed via Student’s unpaired t-test (* $p < 0.05$, *** $p < 0.001$).

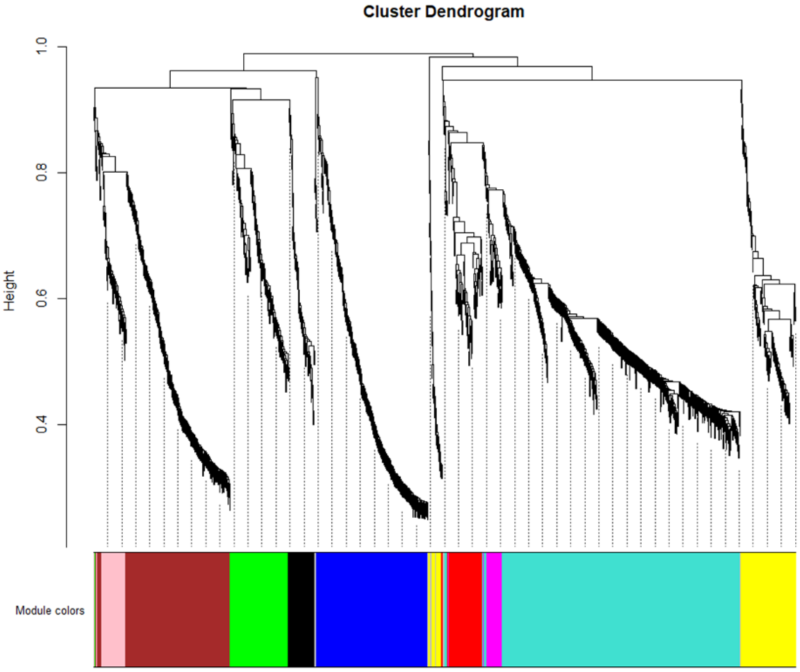


**Fig S6. Dendrogram illustrates module breakdown in 24-week Q84/Q84 bulk dorsal root ganglia sequencing data.** Hierarchical clustering of weighted gene co-expression network analysis modules from 24-week Q84/Q84 dorsal root ganglia bulk RNA sequencing.

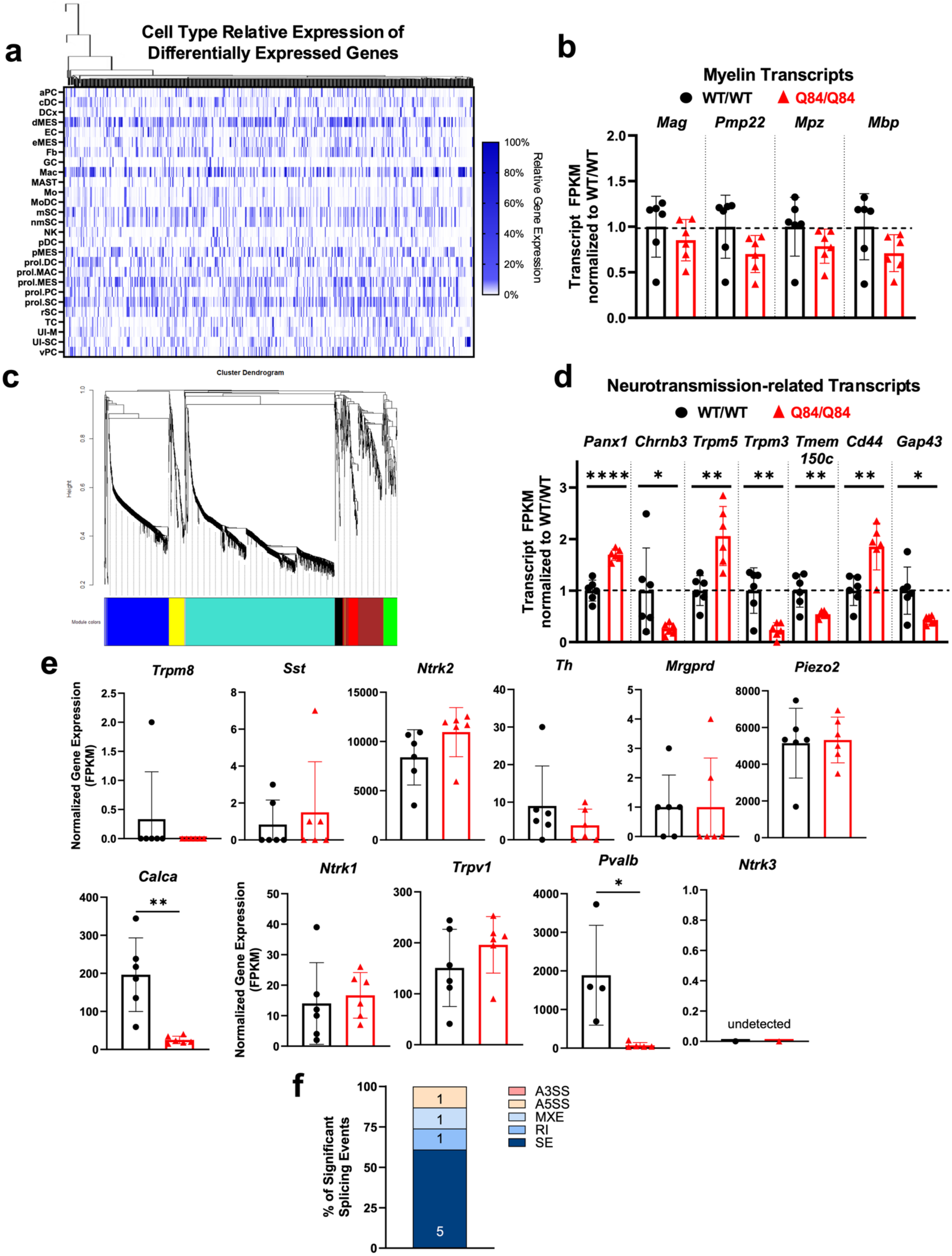

a
Cell Type Relative Expression of Differentially Expressed Genes
aPC
cDC
DCx
dMES
EC
eMES
Fb
GC
Mac
MAST
Mo
MoDC
mSC
nmSC
NK
pDC
pMES
prol.DC
prol.MAC
prol.MES
prol.PC
prol.SC
rSC
TC
UI-M
UI-SC
vPC
100%
80%
60%
40%
20%
0%
Relative Gene Expression
b
Myelin Transcripts
WT/WT
Q84/Q84
Mag
Pmp22
Mpz
Mbp
Transcript FPKM normalized to WT/WT
2.0
1.5
1.0
0.5
0.0
c
Cluster Dendrogram
Height
1.0
0.8
0.6
0.4
0.2
Module colors
d
Neurotransmission-related Transcripts
WT/WT
Q84/Q84
Panx1
Chrnb3
Trpm5
Trpm3
Tmem 150c
Cd44
Gap43
****
*
**
**
**
**
*
Transcript FPKM normalized to WT/WT
3
2
1
0
e
Normalized Gene Expression (FPKM)
Trpm8
2.5
2.0
1.5
1.0
0.5
0.0
Sst
8
6
4
2
0
Ntrk2
15000
10000
5000
0
Th
40
30
20
10
0
Mrgprd
5
4
3
2
1
0
Piezo2
8000
6000
4000
2000
0
Calca
**
400
300
200
100
0
Normalized Gene Expression (FPKM)
Ntrk1
50
40
30
20
10
0
Trpv1
300
200
100
0
Pvalb
*
4000
3000
2000
1000
0
Ntrk3
1.0
0.8
0.6
0.4
0.2
0.0
undetected
f
% of Significant Splicing Events
100
75
50
25
0
1
1
1
5
A3SS
A5SS
MXE
RI
SE

**Fig S7. 24-week bulk Q84/Q84 sciatic nerve sequencing module breakdown, cell type expression of differentially expressed genes, and neurotransmission and myelin-associated transcripts.**

**a** Heatmap of cell enrichment of 24-week Q84/Q84 sciatic nerve differentially expressed genes from cell type expression based on single-nucleus RNA sequencing of injured mouse sciatic nerve [81]. **b** FPKMs of select myelin transcripts normalized to WT/WT levels compared between 24-week WT/WT and Q84/Q84 bulk sciatic nerve. **c** Dendrogram illustrates module breakdown in 24-week Q84/Q84 bulk sciatic nerve sequencing data. **d** FPKMs of neurotransmission-related transcripts normalized to WT/WT levels compared between 24-week WT/WT and Q84/Q84 bulk sciatic nerves. **e** Raw fragments per kilobase of transcript per million mapped reads (FPKMs) of sensory neuron subtype signatures compared between 24-week WT/WT and Q84/Q84 bulk RNA sequencing dataset. **f** Percentage of significantly mis-spliced skipped exon (SE), retained intron (RI), mutually exclusive exons (MXE), alternative 5’ splice site (A5SS), and alternative 3’ splice site (A3SS) events as a proportion of all significant splicing events in 24-week Q84/Q84 and WT/WT sciatic nerve datasets, FDR $< 0.05$, $\Delta$PSI $> 10\%$. All data are represented as mean ± SD. Transcript expression in (b), (d), and (e) was analyzed via Student’s unpaired t-tests. aPC = arterial pericytes, cDC = conventional dendritic cells, dMES, differentiating mesenchymal cells, EC = endothelial cells, eMES = endoneurial mesenchymal cells, Fb = fibroblasts, GC = granulocytes, Mac = macrophages, MAST = mast cells, Mo = monocytes, MoDC = monocyte-derived dendritic cells, mSC = myelinating Schwann cells, nmSC = nonmyelinating Schwann cells, NK = natural killer cells, pDC = plasmocytoid dendritic cells, pMES = perineurial mesenchymal cells, proLDC = proliferating dendritic cells, prol.MAC = proliferating macrophages, prol.MES = proliferating mesenchymal cells, prol.PC = proliferating pericytes, prol.SC = proliferating Schwann cells, rSC = repair Schwann cells, TC = T cells, UI-M = Unidentified cell- monocytes, UI-SC = unidentified cell- Schwann cells, vPC = vascular pericytes.

#### TABLES

**Supplementary Table 1. Number of male and female wildtype and YACQ84 mice enrolled in electrophysiological, behavioral, and histopathology studies by timepoint.**

| | | | 8 weeks | | 16 weeks | | 24 weeks | |
|---|---|---|---|---|---|---|---|---|
| **Figure** | **Panel** | **Genotype** | **Male** | **Female** | **Male** | **Female** | **Male** | **Female** |
| 1 | b | WT/WT | 4 | 5 | 5 | 4 | 3 | 3 |
| | | Q84/Q84 | 4 | 3 | 7 | 5 | 4 | 3 |
| | c | WT/WT | 4 | 5 | 5 | 4 | 3 | 3 |
| | | Q84/Q84 | 4 | 3 | 6 | 5 | 4 | 3 |
| | d | WT/WT | 12 | 15 | 13 | 14 | 10 | 10 |
| | | Q84/Q84 | 13 | 9 | 12 | 8 | 7 | 8 |
| | e | WT/WT | 5 | 7 | 8 | 9 | 6 | 6 |
| | | Q84/Q84 | 3 | 4 | 4 | 4 | 4 | 5 |
| | g | WT/WT | 2 | 5 | 5 | 3 | 3 | 3 |
| | | Q84/Q84 | 4 | 2 | 7 | 5 | 4 | 3 |
| | h | WT/WT | 2 | 5 | 5 | 3 | 2 | 3 |
| | | Q84/Q84 | 4 | 3 | 6 | 6 | 4 | 3 |
| | i | WT/WT | 11 | 15 | 10 | 11 | 12 | 13 |
| | | Q84/Q84 | 14 | 9 | 13 | 10 | 11 | 11 |
| | j | WT/WT | 10 | 14 | 9 | 9 | 8 | 10 |

| | | | | | | | | |
|---|---|---|---|---|---|---|---|---|
| | | Q84/Q84 | 14 | 9 | 12 | 10 | 8 | 9 |
| S1 | a | WT/WT | 10 | 16 | 7 | 9 | 3 | 4 |
| | | Q84/Q84 | 15 | 10 | 12 | 9 | 7 | 4 |
| | b | WT/WT | | | | | 3 | 5 |
| | | Q84/Q84 | | | | | 5 | 0 |
| | c | WT/WT | 10 | 12 | 8 | 10 | 10 | 12 |
| | | Q84/Q84 | 10 | 6 | 11 | 7 | 11 | 11 |
| 2 | c-e | WT/WT | 2 | 2 | | | | |
| | | Q84/Q84 | 2 | 3 | | | | |
| | g | WT/WT | 4 | 2 | | | 3 | 3 |
| | | Q84/Q84 | 2 | 3 | | | 3 | 3 |
| S2 | c | WT/WT | | | 2 | 2 | | |
| | | Q84/Q84 | | | 2 | 3 | | |
| 3 | d,e,f | WT/WT | | | 2 | 2 | | |
| | | Q84/Q84 | | | 3 | 2 | | |
| S3 | b | WT/WT | | | | | 2 | 2 |
| | c | Q84/Q84 | | | | | 1 | 4 |
| S5 | e | WT/WT | | | 2 | 2 | | |
| | f | Q84/Q84 | | | 3 | 2 | | |
| 5 | h | WT/WT | | | | | 1 | 3 |
| | | Q84/Q84 | | | | | 1 | 3 |

**Supplementary Table 2. 8-week YACQ84 sural nerve axon density measurements.**

| Mouse Number | Genotype | Sex | Average Axon Count (across three sections) | Average Quantified Area ($\mu m^2$) | Final Density (axons/ $\mu m^2$) |
|---|---|---|---|---|---|
| b480.2 | WT/WT | F | 915 | 99.6 | 9.18 |
| b574.1 | WT/WT | M | 378.5 | 67.5 | 5.6 |
| b574.3 | WT/WT | M | 898.3 | 126.5 | 7.1 |
| b915.0 | WT/WT | F | 906.6 | 135.5 | 6.69 |
| b474.3 | Q84/Q84 | F | 249.6 | 70.7 | 3.53 |
| b476.0 | Q84/Q84 | M | 309.6 | 71.6 | 4.32 |
| b908.1 | Q84/Q84 | M | 469 | 113.6 | 4.12 |
| b908.2 | Q84/Q84 | F | 412 | 84.3 | 4.88 |
| b908.4 | Q84/Q84 | F | 315.6 | 66.0 | 4.78 |

**Supplementary Table 3. 16-week YACQ84 sciatic nerve axon density measurements.**

| Mouse Number | Genotype | Sex | Average Axon Count (across three sections) | Average Quantified Area ($\mu m^2$) | Final Density (axons/ $\mu m^2$) |
|---|---|---|---|---|---|

| | | | | | |
|---|---|---|---|---|---|
| B454.2 | WT/WT | F | 985.3 | 148.78 | 6.62 |
| B455.5 | WT/WT | M | 1189.6 | 156.0 | 7.62 |
| B458.3 | WT/WT | F | 1019.5 | 179.6 | 5.67 |
| B470.1 | WT/WT | M | 1338 | 160.1 | 8.35 |
| B431.5 | Q84/Q84 | F | 348 | 126.5 | 2.75 |
| B432.3 | Q84/Q84 | M | 533.6 | 105.8 | 5.04 |
| B455.6 | Q84/Q84 | M | 1238.3 | 141.8 | 8.73 |
| B456.1 | Q84/Q84 | M | 1187.6 | 143.8 | 8.25 |

**Supplementary Table 4. 24-week bulk DRG RNA sequencing samples**

| Mouse Number | Genotype | Sex | RIN of RNA sample | Library Name in GEO | Read Counts |
|---|---|---|---|---|---|
| b492.8 | WT/WT | M | 8.3 | 11937-JM-1 | 83,352,972 |
| b554.0 | WT/WT | M | 8.7 | 11937-JM-2 | 93,195,535 |
| b550.4 | WT/WT | M | 8.8 | 11937-JM-3 | 89,075,802 |
| b489.4 | WT/WT | F | 6.9 | 11937-JM-5 | 79,656,445 |
| b489.3 | WT/WT | F | 8.3 | 11937-JM-6 | 72,982,630 |
| b482.1 | Q84/Q84 | M | 8.7 | 11937-JM-7 | 78,313,914 |
| b546.0 | Q84/Q84 | F | 8.7 | 11937-JM-11 | 83,044,226 |
| b546.2 | Q84/Q84 | F | 8.8 | 11937-JM-12 | 88,620,553 |
| b498.5 | Q84/Q84 | F | 8.5 | 11937-JM-13 | 73,438,428 |
| b498.6 | Q84/Q84 | F | 8.3 | 11937-JM-14 | 83,668,681 |

**Supplementary Table 5. Differentially expressed genes from 24-week YACQ84 DRG (see associated excel file)**

**Supplementary Table 6. Significant WGCNA modules from 24-week DRG differentially expressed genes (see associated excel file)**

**Supplementary Table 7. Significant gene ontology terms from 24-week DRG differentially expressed genes (see associated excel file)**

**Supplementary Table 8. Significant gene ontology terms from 24-week DRG differentially spliced exons (see associated excel file)**

**Supplementary Table 9. 24-week bulk sciatic nerve RNA sequencing samples**

| Mouse Number | Genotype | Sex | RIN of RNA sample | Library Name in GEO | Read Counts |
|---|---|---|---|---|---|
| b536.2 | WT/WT | F | 9 | 15728-JM-1 | 88349851 |

| | | | | | |
|---|---|---|---|---|---|
| b554.0 | WT/WT | M | 9.8 | 15728-JM-2 | 94701782 |
| b550.4 | WT/WT | M | 9.3 | 15728-JM-3 | 84034059 |
| b482.1 | Q84/Q84 | M | 9.1 | 15728-JM-4 | 92192432 |
| b528.2 | Q84/Q84 | M | 8.8 | 15728-JM-5 | 87383921 |
| b536.7 | Q84/Q84 | M | 8 | 15728-JM-6 | 94119624 |
| b546.2 | Q84/Q84 | F | 7.4 | 15728-JM-7 | 92986433 |
| b704.0 | WT/WT | M | 8.6 | 15728-JM-8 | 95749799 |
| b569.0 | WT/WT | F | 8.3 | 15728-JM-9 | 82692055 |
| b578.3 | WT/WT | F | 9 | 15728-JM-10 | 101701169 |
| b603.1 | Q84/Q84 | F | 8.5 | 15728-JM-11 | 95553936 |
| b603.2 | Q84/Q84 | F | 7.9 | 15728-JM-12 | 91976072 |

**Supplementary Table 10. Differentially expressed genes in 24-week YACQ84 sciatic nerves (see associated excel file)**

**Supplementary Table 11. Significant WGCNA modules from 24-week sciatic nerve differentially expressed genes (see associated excel file)**

**Supplementary Table 12. Significant gene ontology terms from 24-week sciatic nerve differentially expressed genes (see associated excel file)**
